# ReproMB Atlas: a web-based tool for mining the female reproductive tract and the gut microbiomes

**DOI:** 10.64898/2026.12.23.776308

**Authors:** Ignacio Garach Vélez, Irene Leonés-Baños, Bárbara A. Folch, Beatriz Jalón, Vicente Abad, Shenghui Zhou, Congying Yang, Celia M. Tenorio, Eduardo Salas-Espejo, Aida Rodríguez-Santisteban, Inmaculada Pérez-Prieto, Andres Salumets, Inmaculada Moreno, Carlos Simón, Alberto Guillén, Francisco M. Ortuño, Ignacio Rojas, José Antonio Castilla, Luis J. Herrera, Signe Altmäe

## Abstract

**Background:** Microbes play an important role in host homeostasis, metabolism and immune regulation, and alterations in their compositions have been associated with different gynaecological and reproductive disorders. However, individual studies are constrained by small sample sizes, cross-study heterogeneity and technical batch effects, and there is limited consensus on what constitutes a core microbiome at each reproductive site in health and disease. We aimed to build a harmonised microbiome reference atlas and an online, interactive analysis tool that integrates the raw sequencing data across all studies, anatomical sites and clinical conditions related to female reproductive and gynaecological health.

**Results:** Through a living systematic review of original human studies indexed in PubMed between 2007 and 4 July 2026, raw 16S rRNA gene sequencing data and sample-level metadata from 113 datasets of 85 studies were integrated. All datasets were uniformly reprocessed with a single Nextflow pipeline built on QIIME 2, and *Lactobacillus* was resolved into four common species groups. The current release (2026.11) comprises of 13,243 samples from six anatomical sites (vagina, cervix, cervicovaginal niche, endometrium, rectum and gut), covering healthy controls and 21 gynaecological and reproductive conditions, with a catalogue of 927 taxa. The ReproMB Atlas (https://repromb.ugr.es) is an open-access, online and interactive analysis tool: without bioinformatic expertise, users can define a cohort, inspect its composition, compare clinical groups for relative abundance, alpha and beta diversity, screen for candidate differentially abundant genera and check individual taxa across conditions and studies, with an optional contaminant watchlist for low microbial biomass sites.

**Conclusions:** The ReproMB Atlas provides a dynamic reference infrastructure that bridges fundamental microbial ecology with clinical translation potential in female gynaecological and reproductive medicine. By pooling uniformly reprocessed data to increase statistical power, it is a step towards defining the core microbiome of each reproductive site and identifying novel candidate biomarkers in health and disease.

## Background

Gynaecological and reproductive conditions affect hundreds of millions of women worldwide, yet female health has historically been under-researched and underfunded. Women spend, on average, 25% more of their lives in poor health than men [1]. Common gynaecological diseases, such as endometriosis affects approximately 10% of women of reproductive age, around 190 million worldwide [2], and polyendocrine metabolic ovarian syndrome (PMOS; previously termed polycystic ovary syndrome) affects 10–13% of women of reproductive age, while up to 70% of whom remain undiagnosed [3]. Further, infertility affects one in six adults at some point in their lives [4], gynaecological cancers account for nearly 1.5 million new cases annually [5], and pregnancy complications remain common, with an estimated 23 million miscarriages and >13 million preterm births every year [6, 7]. For most of these conditions, the aetiology remains poorly understood, and preventive and therapeutic options are limited.

Microbes, constituting a highly complex and dynamic ecosystem colonising multiple body sites with important functions in host metabolism, immune homeostasis, oestrogen metabolism and overall health [8, 9], have been associated with different gynaecological and reproductive disorders. Indeed, perturbations in microbial composition across reproductive niches and the gut have been linked to endometriosis [10], PMOS [11], recurrent implantation failure (RIF), unexplained infertility and gynaecological malignancies, among others [12].

The gut microbiome is closely linked to female reproductive and gynaecological health [12,13], as certain bacterial strains regulate oestrogen levels by secreting β-glucuronidase, an enzyme that reactivates conjugated oestrogens and returns them to circulation [14]. Furthermore, gut bacteria influence hormone production by fermenting dietary fibres into short-chain fatty acids (SCFAs), with specific SCFAs like butyrate directly regulating progesterone and oestradiol synthesis [15]. The microbiome is highly dynamic, and factors such as lifestyle, diet, and the administration of pro-, pre-, syn- and postbiotics, or antibiotics can efficiently modify the microbial composition [16–18]. Thus, defining the microbial composition throughout the female reproductive tract in health and disease could open new avenues for the prevention, diagnosis and treatment of female reproductive and gynaecological conditions.

Large-scale initiatives, including the Human Microbiome Project (HMP) [19] and subsequent resources such as mBodyMap [20], microbioTA [21], MAMI [22] and MetaMap [23], have established essential reference catalogues and multi-omics frameworks that continue to shape microbiome science. These landmark projects have provided curated datasets and analytical infrastructures, laying the groundwork for systematic exploration of microbiome–host interactions across populations. Despite these achievements, the female reproductive tract microbiome as a whole remains comparatively underexplored. While comprehensive atlases exist for the gut [24], respiratory [25], and skin microbiomes [26], resources specifically integrating microbial data from the reproductive niches are scarce, and existing vaginal resources (e.g. VIRGO2 gene catalogue [27]) focus on a single niche. This knowledge deficit is particularly important given the paradigm shift viewing gynaecological disorders not merely as localised pelvic conditions, but as systemic, often immune-mediated inflammatory syndromes deeply intertwined with host–microbiome crosstalk [28, 29]. However, translating current findings in the field into reliable biomarkers remains severely hindered by current technical bottlenecks, being heavily constrained by small sample sizes, limited geographical diversity, and profound methodological heterogeneity [16, 30]. Variations in DNA extraction protocols, the targeting of different 16S rRNA gene hypervariable regions and divergent bioinformatic pipelines introduce batch effects, and clinical confounders are often not controlled; both obscuring biological signals [10, 31]. Furthermore, low microbial biomass niches within the upper reproductive tract are highly susceptible to environmental and reagent contamination, which demand stringent, uniform decontamination filtering that independent studies rarely implement in a standardised manner [32–34]. Consequently, cross-study comparisons remain fragmented, detection power limited and reproducibility restricted.

To address these unmet needs, we develop the ReproMB Atlas, an open, online interactive microbial reference framework built through a living systematic review and the integration of individual sample-level raw sequencing data and metadata (see introductory video in **Additional file 1**). This resource integrates raw 16S rRNA gene sequencing data across multiple anatomical niches, currently including the vagina, cervix, cervicovaginal niche, endometrium, rectum and the gut, offering a no-code platform for cross-site comparison. By uniformly reprocessing datasets through a standardised bioinformatic workflow, the atlas removes the heterogeneity introduced by divergent analysis pipelines and allows microbial profiles to be systematically mapped across health and diverse gynaecological and reproductive conditions. Our aim was to assemble a reference cohort for each anatomical site, as a first step towards identifying its core microbiome. Using the web platform, users can define a cohort, examine its composition, compare clinical groups in terms of microbial relative abundances, alpha diversity and beta diversity, select candidate genera with differential abundance, and analyse individual taxa across different conditions and studies. Ultimately, the ReproMB Atlas aims to bridge fundamental microbiome science with clinical translation, providing a robust foundation to identify the microbial determinants of gynaecological and reproductive diseases and conditions.

## Methods

### Literature search strategy and selection criteria

This living systematic review adhered to the Preferred Reporting Items for Systematic Reviews and Meta-Analyses (PRISMA) 2020 statement [35] and its extension for living Systematic Reviews (PRISMA-LSR) [36], which was registered in PROSPERO (CRD420261443155). Independent reviewers (BAF, SZ, CY, CMT, ES-E, AR-S, IP-P, and IL-B) searched the PubMed database from 2007 to 4 July 2026. Discrepancies were resolved by an independent researcher (SA). Initially, records retrieved from the systematic search were screened first by the title and then by the abstract, followed by a full-text assessment. A snowballing method [37], manually tracking references, was subsequently employed to hand-search the reference lists of included articles and reviews to identify supplementary studies. Integration of the raw data into the atlas required access to the raw sequencing data and sample-level metadata. When these were not publicly available, the corresponding authors were contacted, and studies whose data could not be obtained or did not pass the technical validation were excluded.

To ensure the inclusion of relevant research, the following eligibility criteria were applied: studies analysing microbial communities through 16S rRNA gene sequencing; exploring microbial composition in relation to any gynaecological condition (complete list of gynaecological and reproductive conditions is presented in **Additional file 2: Table S1**); and conducting exclusively in human subjects (the search equations are indicated in **Additional file 2: Table S2**). The exclusion criteria comprised studies involving pregnancy-related samples, including placenta and amniotic fluid; articles written in languages other than English; reviews, systematic reviews, meta-analyses, conference abstracts, posters, case reports, and editorials.

### Data extraction and metadata curation

For each eligible study, data extraction was performed including the following information: study groups and diagnosis, sample size; participant characteristics (age, body mass index [BMI], ethnicity); body site analysed; sample type and sampling method, including storage conditions; 16S rRNA gene hypervariable region analysed and primer sequences; use of negative controls; availability of metadata; and accessibility of raw data. An additional manual curation process was performed to validate and complement the information retrieved from the public databases, which was often incomplete or inconsistently annotated. This step involved cross-checking each study against its corresponding publication to confirm key sequencing details, including read length and library layout (single-end or paired-end). Furthermore, primer sequences and targeted hypervariable regions were carefully verified directly from the original articles to ensure accurate methodological characterisation.

Further, a detailed metadata curation was conducted at the sample level to standardise key variables across the studies for integration into the atlas. This process enabled the assignment of controlled vocabulary fields, including project, site (body location) and condition, which captured the main experimental group. Additional variables such as age, BMI, ethnicity, and menstrual cycle were also harmonised when available. This process further enabled the identification and exclusion of non-desired samples, such as non-human data, RNA-seq experiments, mock communities, and negative controls, ensuring consistency and quality in the subsequent processing.

### Sequencing data processing

Raw paired-end and single-end 16S rRNA gene amplicon reads were retrieved from the Sequence Read Archive (SRA) of the National Center for Biotechnology Information (NCBI), the European Nucleotide Archive (ENA), the Genome Sequence Archive (GSA) of the National Genomics Data Center (NGDC), the China National GeneBank (CNGB) and the National Omics Data Encyclopedia (NODE). All datasets were reprocessed from the raw reads with the same Nextflow pipeline [38] built around QIIME 2 (amplicon distribution, v2025.7) [39] and DADA2 [40], using the same software versions, reference database and predefined decision rules; no published feature tables were reused. Because repository annotations were often incomplete or inconsistent, the hypervariable region and read orientation were checked against the reads themselves, and the inferred values were used whenever they did not match the annotation.

Primers were removed by position or, when they occurred at the hypervariable positions, by sequence with cutadapt [41]. Forward and reverse truncation lengths were chosen per dataset from the empirical per-position quality profile (the position at which the 25th-percentile quality drops below Q20, or the 9th-percentile quality below Q15, without exceeding the length retained by 80% of reads), extended when necessary to preserve sufficient forward–reverse overlap for the expected amplicon size. Amplicon sequence variants (ASVs) were inferred with DADA2 [40], including its internal chimera removal (consensus method). Paired-end datasets whose truncated reads could not span the amplicon were denoised from forward reads only, and Ion Torrent and 454 reads were processed as single-end reads. In datasets where quality scores were synthetic (a constant Phred score along the read), which prevents DADA2 from learning an error model, were denoised with Deblur [42] after primer removal, read merging and trimming to a common length.

Taxonomy was assigned with a naive Bayes classifier (QIIME feature-classifier classify-sklearn) [43] trained on SILVA 138.2 (SSU NR99) reference sequences and taxonomy [44] obtained with RESCRIPt [45] and restricted per primer pair to the amplified fragment via QIIME feature-classifier extract-reads before training; classifiers were cached and reused across the datasets sharing the same primer pair. Features not assigned to the domain Bacteria, as well as mitochondrial and chloroplast sequences, were removed before collapsing into genus level. Within each anatomical site, genera with a mean relative abundance below 0.01% that did not reach 1% in any sample were removed; *Lactobacillus* and its species groups were always kept, so that its breakdown would be complete in every site.

Datasets were excluded when the raw reads were unavailable or could not be matched to the curated sample metadata, when the reads were not 16S rRNA gene amplicons, when several hypervariable regions had been sequenced for the same sample, when the targeted region or primers could not be determined or when processing failed. Samples with no reads assigned to any genus were excluded. Uniform reprocessing reduces major differences rising from the use of different bioinformatic pipelines, but cannot eliminate those caused by study design, DNA extraction, primer choice or sequencing platform; those factors were therefore recorded as metadata so they could be used to filter or stratify analyses within the atlas.

*Lactobacillus* species-group subclassification was performed following the phylogenomics-informed amplicon taxonomy approach [46]. A custom DADA2-compatible reference database was constructed from the 16S rRNA gene sequences of representative genomes in the Genome Taxonomy Database (GTDB) release 05-RS95 (bac120_ssu_reps_r95) [47], successively filtered to the family *Lactobacillaceae* and to the genus *Lactobacillus*, as redefined following the 2020 reclassification of the family [48]. Reference sequences were then assigned to the four common *Lactobacillus* subgroup designations: the *L. crispatus* group (*L. crispatus*, *L. acidophilus*, *L. amylolyticus*, *L. amylovorus*, *L. gallinarum*, *L. helveticus*, *L. kefiranofaciens*, *L. kitasatonis*); *L. iners* (monotypic); the *L. gasseri* group (*L. gasseri*, *L. johnsonii*, *L. paragasseri*); and the *L. jensenii* group (*L. jensenii*, *L. psittaci*). All remaining *Lactobacillus* species were retained under the genus label without subgroup assignment. For each study, representative sequences of ASVs previously classified as *Lactobacillaceae* by SILVA 138.2 were extracted and classified against the custom database using dada2::assignTaxonomy() [40] with a minimum bootstrap threshold of 50% and reverse-complement matching enabled. Species-group abundances were expressed as relative abundance of total bacteria per sample.

### Web application

The ReproMB Atlas is an online tool that runs in any web browser and does not require registration, programming skills or software installation. It consists of three parts: a database that stores the harmonised atlas tables, an analysis server that performs all calculations, and a user interface that displays the results as interactive figures and tables. Analyses are computed on the server when needed, with computationally intensive results stored and reused when user changes the selected site, conditions or filters, so that every user works with the same uniformly processed data and the same analysis code. The analysis server was written in Python, the database uses PostgreSQL and the interface was developed with the Vue.js framework; a complete technical description is provided in **Additional file 3**.

The ReproMB Atlas is hosted and maintained on servers of the University of Granada (UGR), Spain. The server stores the harmonised atlas tables (genus-level count and abundance tables, *Lactobacillus* species-group abundances and harmonised sample metadata), together with the application programming interface and the compiled web client. The database, the analysis server and the web server run in separate Docker containers, which use HTTPS for secure communication. Raw sequencing reads are not redistributed; they remain in their original public repositories (SRA, ENA, GSA/NGDC, CNGB and NODE) and are referenced through their accession numbers. The platform is served exclusively over HTTPS, and technical maintenance, security updates and data releases are carried out by the ReproMB Atlas team.

In line with its design as a living systematic review [36], the ReproMB Atlas will be updated twice per year. At each update, the literature search is manually re-run, newly eligible studies are screened and curated following the procedures described above, the raw data are processed with the same pipeline and reference databases, and the atlas tables and web platform are refreshed. Each release is identified on the website by its year and month of release (e.g. 2026.11 for the current release). Users cannot upload or analyse their own samples directly within the tool; to be incorporated, datasets must first be deposited in a public repository and then integrated into the atlas.

The initial design and prototype of the ReproMB Atlas web application were conceived and implemented without the use of AI tools, however, in the later development stages, large language models (Opus 5.5) were used as coding assistants in an iterative process, always under strict and explicit revision by the authors (all generated codes were reviewed and tested).

### Statistical methods implemented in the platform

The platform offers interactive online diversity calculations, each computed on the server for the cohort, groups and metadata filters defined by the user. All tests are two-sided and a threshold of 0.05 is used to highlight the results. Analyses were implemented in Python 3.11 with scikit-bio v0.7.4 [49] (alpha and beta diversities), SciPy v1.17.1 (Mann–Whitney *U* and Kruskal–Wallis tests), scikit-posthocs v0.14.0 (Dunn’s post hoc) and umap-learn v0.5.12 (uniform manifold approximation and projection [UMAP] on Aitchison distances), and in R 4.6.1 (Bioconductor 3.23) with metagenomeSeq v1.54.0 [50] and limma v3.68.5 [51] for differential abundance analysis. Of note, six main analytical tools are available:

i. Taxonomic composition. Stacked bar plots show the mean microbial relative abundances of each genus by condition or by user-defined group. The most abundant genera across all conditions or groups are displayed individually (15 by default). Users can adjust the number of genera shown, while the remaining genera are grouped under “Others.” Switching to table view displays all genera. At the reproductive tract sites, *Lactobacillus* species group are also shown.
ii. Alpha diversity. The Shannon index and observed richness are compared with the Mann–Whitney *U* test for two groups. For more than two groups, the Kruskal–Wallis test is followed by Dunn’s post hoc test with Holm correction. Optionally, the comparison can be adjusted for study, age and/or BMI with a linear model (alpha diversity ∼ group + covariates), with study included as a fixed effect; the adjusted difference with its 95% confidence interval and *p*-value is reported, together with the *p*-value of each study separately (Mann–Whitney *U* or Kruskal–Wallis test).
iii. Beta diversity. Dissimilarity between the samples is measured with the Aitchison distance: the Euclidean distance between centered-log-ratio transformed profiles, after multiplicative replacement of zeros. Differences in overall composition between the groups are tested by permutational multivariate analysis of variance (PERMANOVA; 999 permutations), with R² reported as the effect size [52]. They are displayed in a principal coordinates analysis (PCoA) of the same distances, with the variance explained by the first two axes.
iv. UMAP. A uniform manifold approximation and projection of the Aitchison distances between all samples of a site [56]. It can be coloured by study, 16S rRNA gene region, sequencing platform or instrument to explore the technical structure in the data.
v. Differential abundance. Genera are tested with the zero-inflated Gaussian mixture model of metagenomeSeq (fitZig) [50], on counts normalised by cumulative-sum scaling (CSS), restricted to genera with reads in at least 5% of the selected samples (also to the *Lactobacillus* groups, where applicable). The model includes the group and optionally, age, BMI and study. Study is included by default whenever at least one study contributes samples to more than one group. Significance is assessed with the moderated t-statistic of the group coefficient for two groups, or a moderated F-test across group coefficients for more than two groups, with false discovery rate (FDR) correction across all tested genera [51]. Log2 fold changes, prevalence and mean relative abundance per group are reported alongside.
vi. Cross-study search. For any genus, the *Search* module reports its mean relative abundance and prevalence in each condition and in each study, at one site or across all sites. Users can check whether an association is consistent across different studies.

### Low microbial biomass contamination control

Because low microbial biomass niches of the upper reproductive tract are particularly susceptible to reagent and laboratory contamination, contaminant-aware analysis was integrated into the platform. As negative controls were not used in most of the endometrial studies, we created an optional ‘contaminant watchlist’ within the atlas web interface to empower users to investigate and account for these potential technical artefacts interactively. This initial consensus watchlist was compiled by synthesising data from landmark multi-study contamination benchmarks [32, 54] and comprises of 50 bacterial genera frequently reported as recurrent reagent or laboratory contaminants (**Additional file 2: Table S3**). When the ‘Filter contamination’ option is enabled by the user, these specific taxa are programmatically removed from the downstream analytical and visualisation results. The filter is enabled by default for endometrial samples, a low microbial biomass site, and disabled by default for the other sites; when it is disabled for endometrial samples, significant candidate biomarkers that belong to the watchlist are highlighted with a warning. Recognising that automated, rigid filtering risks eliminating low-abundance genuine taxa [55], the platform implements this feature as a flexible user-controlled toggle accompanied by an explicit methodological guidance notice: *‘Genera on the contaminant watchlist are common reagent and laboratory contaminants, but some may be genuine members of reproductive tract communities. Removing them is optional: compare results with and without this filter, check whether a signal is driven by a single study, and consider biological plausibility and the controls reported in the original studies.’* Listing in the watchlist alone does not establish contamination in an individual sample and cannot replace study-specific negative controls.

## Results

### Selection of studies

The study selection process followed the PRISMA 2020 statement alongside its extension for living systematic reviews (PRISMA-LSR) (see PRISMA-LSR checklist in **Additional file 2: Table S4** and the PRISMA flow diagram in **Fig. 1**). Briefly, the PubMed search yielded a total of 3,324 records. Screening by the title excluded 1,571 records, and screening of the abstracts excluded a further 1,304 studies. Of the 449 reports sought for retrieval, 17 were excluded, and from the remaining 432 studies for full text evaluation, 80 studies were integrated into the ReproMB Atlas. The 352 studies could not be integrated due to no accessible raw sequencing data, samples could not be correctly identified, or were excluded after technical validation. From the 332 studies where authors were contacted to recover missing or poorly annotated data, only 45 replied (13.6%). In parallel, 5 studies from the manual citation search were included. Altogether, study selection ended with a total of 85 studies (113 datasets) for developing and training the ReproMB Atlas (**Fig. 1**).

**Fig. 1.**
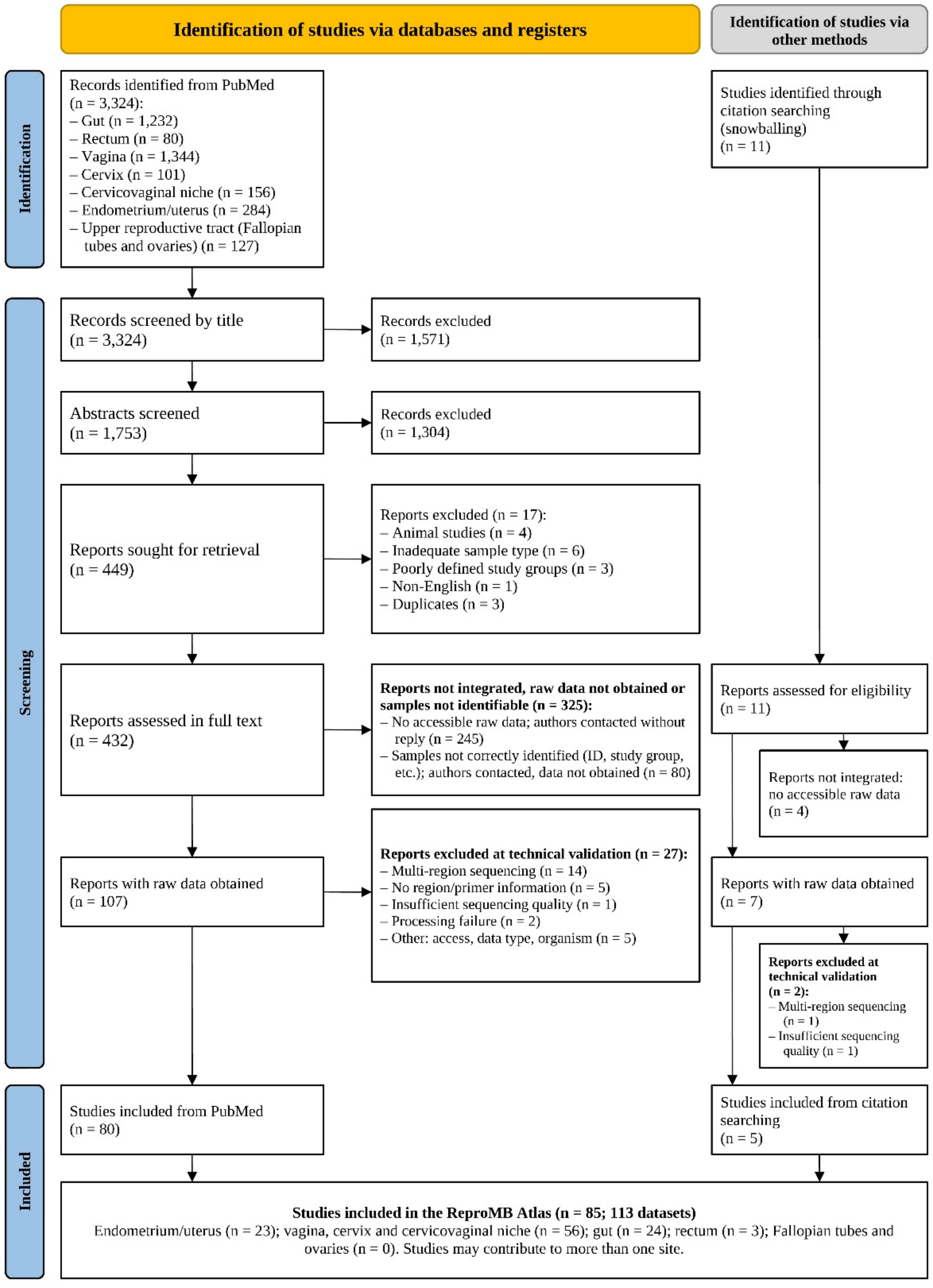
PRISMA 2020 flow diagram of study identification, screening and integration into the ReproMB Atlas. Records were identified through PubMed and through citation searching (snowballing). PRISMA, Preferred Reporting Items for Systematic Reviews and Meta-Analyses.

### Data summary

The current curated ReproMB Atlas database encompasses a total of 13,243 individual participant samples derived from 113 raw sequencing datasets from 85 studies. Throughout this work, a study refers to an independent research with its own cohort and sampling protocol, whereas a dataset refers to the subset of samples from a given study collected at a single anatomical site (i.e. a study × site combination). All datasets went through a uniform workflow comprising study identification and curation, metadata harmonisation, per-study reprocessing with a common pipeline including dedicated *Lactobacillus* species-group classification, and integration into the ReproMB Atlas web platform (**Fig. 2**). Uniform bioinformatic reprocessing resolved a catalogue of 927 distinct microbial taxa (923 genera and four *Lactobacillus* species groups) distributed across healthy cohorts and 21 gynaecological and reproductive conditions. In terms of anatomical coverage, the samples were distributed across six distinct niches: vagina (n=8,282), endometrium (n=2,129), gut (n=1,540), cervix (n=1,083), rectum (n=177) and cervicovaginal niche (n=32). Eight studies provided both gut or rectal and reproductive tract samples from the same cohorts (**Additional file 4: Table S5**). Although the search strategy also targeted the Fallopian tubes and ovaries, no eligible study providing accessible raw sequencing data and sample-level metadata was identified.

**Fig. 2.**
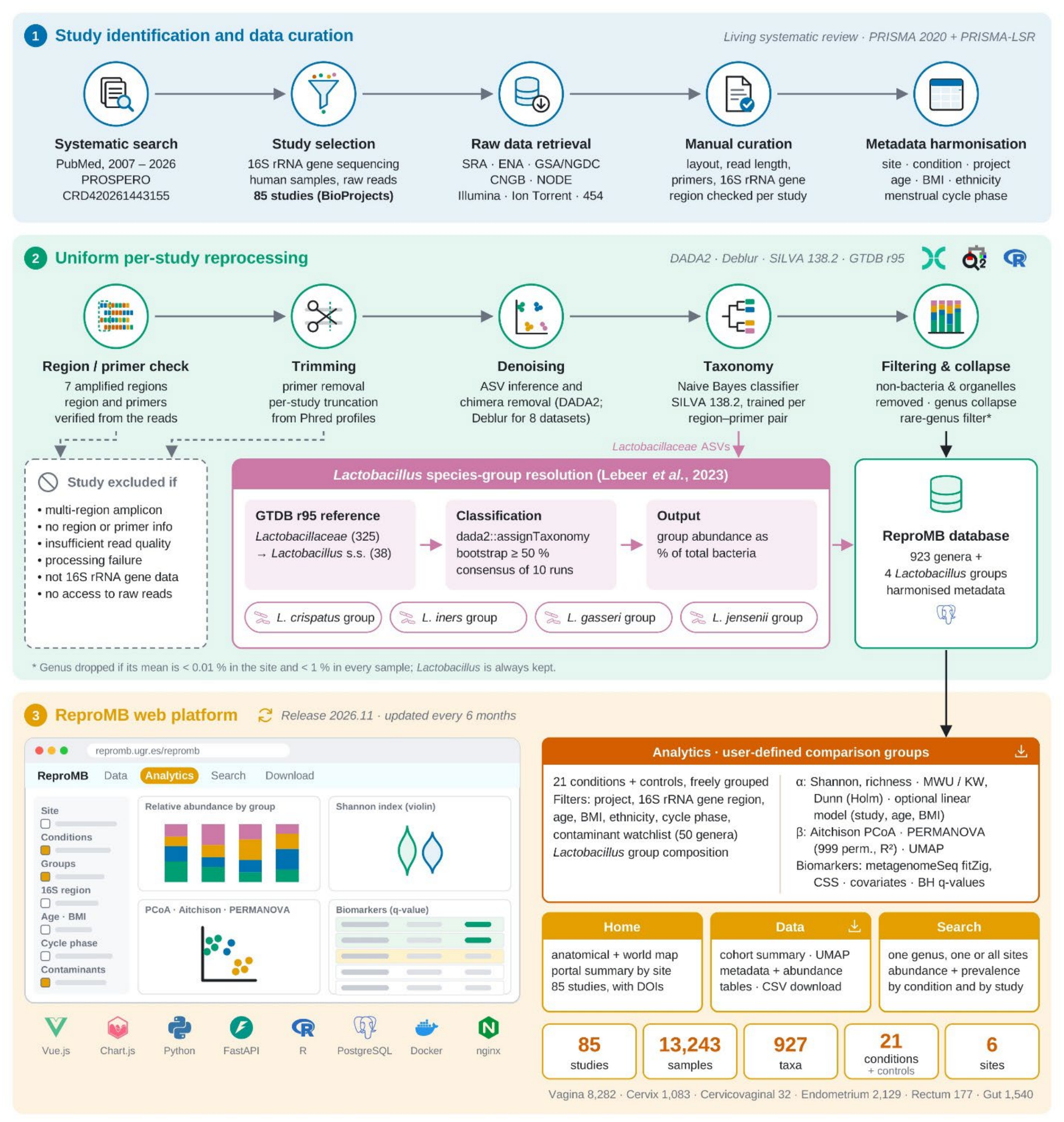
Workflow of the ReproMB Atlas. **1)** Study identification and data curation. **2)** Uniform reprocessing of raw 16S rRNA gene data, including *Lactobacillus* species-group resolution. **3)** Integration into the interactive web platform.

The studies originated from 22 countries (**Fig. 3A**), where most samples originate from China (n = 4,834), Belgium (n = 3,449) and the United States (n = 2,348), which together account for 80% of all samples. This variable reflects where each study was conducted and not the ethnicity of the participants, which was reported for 5,982 samples (45%) and included women of White, Asian, Black and other ethnicities.

**Fig. 3.**
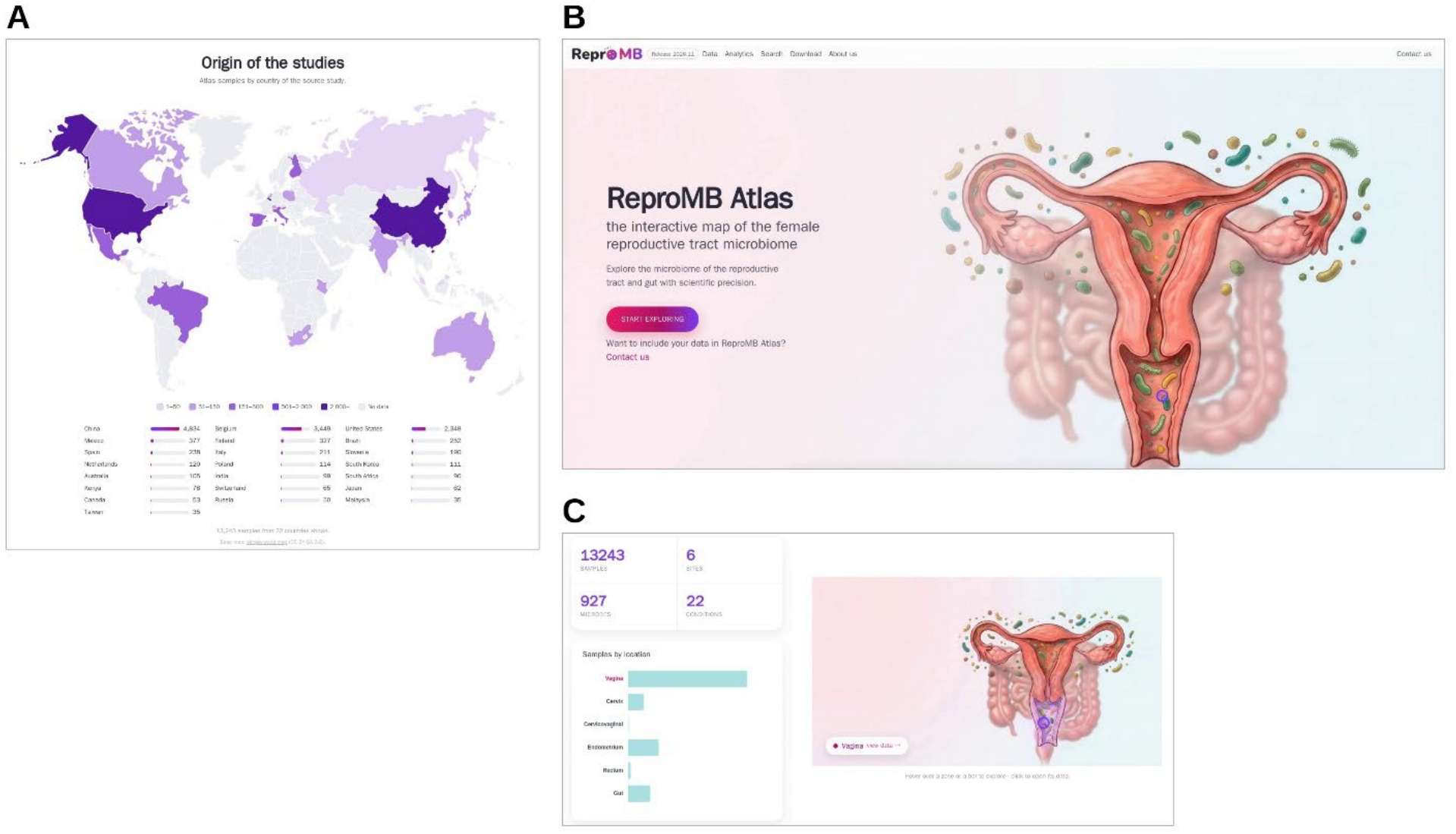
Home page of the ReproMB Atlas (https://repromb.ugr.es). (**A**) Geographic origin of the samples, by country of the source study, shown as a choropleth map and a ranked list (13,243 samples from 22 countries). (**B**) Landing page. (**C**) Data portal summary showing the number of samples, anatomical sites, microbial taxa and clinical conditions currently available, the distribution of samples by anatomical site and the interactive anatomical diagram of the female reproductive tract and the gut. Hovering over or clicking an organ (here, the vagina) selects the corresponding site and opens its data.

### ReproMB Atlas: an online, interactive analysis tool

ReproMB Atlas is not a static repository of published results but an online, interactive tool in which users explore and analyse the data by themselves. The platform sits directly on the harmonised atlas tables produced by the reprocessing workflow, so that every analysis is performed on uniformly processed data (**Fig. 2, panel 3**). The atlas is freely accessible at https://repromb.ugr.es. All summaries, statistics and plots are computed on the server from the harmonised atlas tables and recalculated each time the user changes the selected anatomical site, clinical conditions or metadata filters, so that every view reflects the cohort the user has defined. Within a single session, a user can therefore define a cohort, inspect its composition, compare clinical groups for relative abundance, alpha diversity and beta diversity, screen for candidate differentially abundant genera and check individual taxa across conditions and studies. A video abstract presenting the atlas and demonstrating the platform is available (see **Additional file 1**).

The platform comprises of three linked modules: *Data*, to explore and define cohorts; *Analytics*, to compare user-defined groups; and *Search*, to query individual taxa across conditions and studies. All three modules are reached from an interactive anatomical diagram of the female reproductive tract and the gut/rectum, in which hovering over or clicking an organ selects the corresponding site (**Fig. 3B–C**). Chart and table representations can be switched interactively, and aggregated outputs, including abundance tables and candidate-biomarker results, can be exported as CSV files. No programming expertise or local computational resources are required at any step.

### *Data* module: cohort definition and exploration

In the *Data* module, the user first selects an anatomical site and then the clinical conditions to be included, with the number of available samples displayed next to each condition. The resulting cohort can be further stratified by any harmonised metadata recorded for that site: sequenced 16S rRNA gene hypervariable region, source project, ethnicity, age range and BMI range and, for endometrial samples, menstrual cycle phase where reported. To avoid uninformative options, a filter is displayed only when the selected site contains at least two levels of that variable. A cohort summary panel reports the resulting sample size, the mean and range of age and BMI, and sample counts per project and per ethnicity, thereby making the composition and any study-level imbalance of the selection visible before any comparison is performed.

For the selected cohort, the *Data* module lists every genus detected together with the number of samples and studies in which it occurs, its mean, median and standard deviation (SD) of relative abundance, and direct links to the corresponding ENA and NCBI Taxonomy records. The *Lactobacillus* entry can be expanded to display the four species groups resolved by our dedicated classifier (*L. crispatus*, *L. iners*, *L. gasseri* and *L. jensenii* groups), providing sub-genus resolution for the taxon that dominates the reproductive tract communities (**Fig. 4A**). A UMAP ordination of all samples from the selected site complements the table and offers an immediate overview of the community structures across different conditions and studies (**Fig. 4B**).

**Fig. 4.**
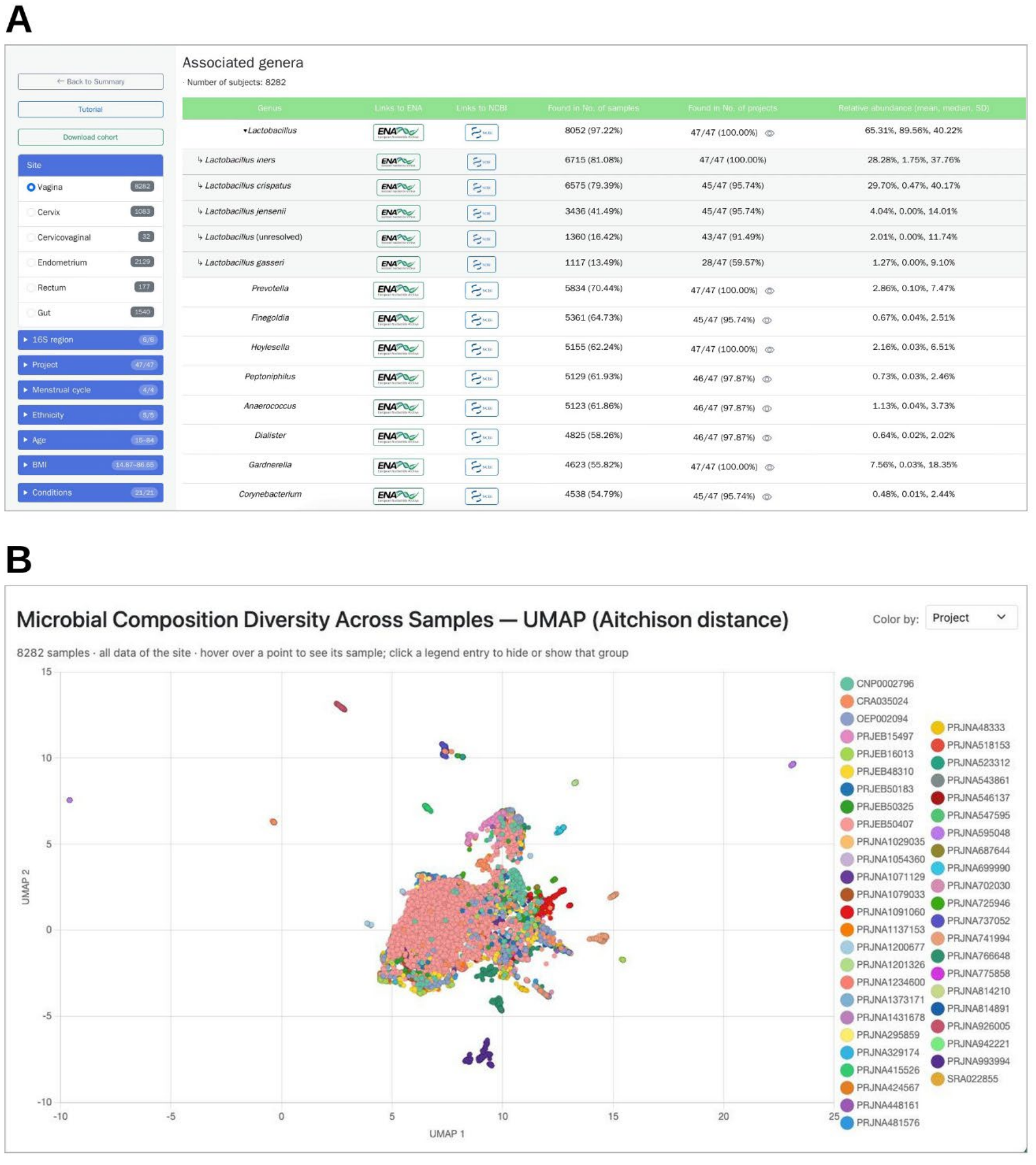
*Data* module of the ReproMB Atlas, illustrated with vaginal samples. Vaginal samples (n = 8,282 from 47 projects). (**A**) Cohort definition panel, with anatomical site selection and metadata filters (16S rRNA gene region, project, menstrual cycle phase [endometrial samples only], ethnicity, age, body mass index and clinical condition) (left), and table of associated genera (right), reporting for each genus the number and percentage of samples and projects in which it was detected, its relative abundance (mean, median and standard deviation) and links to the corresponding European Nucleotide Archive (ENA) and NCBI Taxonomy records. The *Lactobacillu*s entry is expanded to display the species groups resolved by the dedicated classifier. (**B**) Uniform manifold approximation and projection (UMAP) ordination, based on Aitchison distances, of all samples from the selected site; each point represents one sample, coloured by its source project. This view is intended to explore the technical structure of the data, as samples clustering by project, 16S rRNA gene region or sequencing platform indicate batch effects. Points can also be coloured by 16S rRNA gene region, sequencing platform or instrument. Clicking a legend entry hides or shows that group, and hovering over a point displays its sample identifier and group, so the position of any study, region or platform in the ordination can be inspected directly.

### *Analytics* module: user-defined group comparisons

In the *Analytics* module, the same metadata filters can be applied (**Fig. 5A**), and the user assigns any combination of the clinical conditions available for a site to up to four comparison groups (**Fig. 5B**), for example endometriosis vs. healthy controls. All analyses are then recalculated for that grouping:

i. Microbial relative-abundance profiles of the most abundant genera, with the remaining genera pooled as ‘Others’, displayed per condition and per group (**Fig. 5C–D**).
ii. *Lactobacillus* species-group composition per condition and per group, for the reproductive tract sites (**Fig. 5E**).
iii. Alpha diversity (Shannon index and observed richness), displayed as violin plots and compared with the Mann–Whitney *U* test (two groups) or the Kruskal–Wallis test followed by Dunn’s post hoc test with correction for multiple testing (more than two groups) (**Fig. 5F**), optionally adjusted for study, age and/or BMI.
iv. Beta diversity, computed as Aitchison distances, which account for the compositional nature of sequencing data [53], and displayed as PCoA ordinations coloured by condition and by group, with group separation summarised by PERMANOVA (*p*-value and R², the proportion of variance explained) (**Fig. 5G**).
v. A table of differentially abundant genera detected, for each group, detection prevalence (positive samples/total samples, %) and mean ± SD relative abundance, together with the log2 fold change, the *p*-value of the metagenomeSeq test (zero-inflated Gaussian mixture model, fitZig, on cumulative-sum-scaled counts) and the FDR-adjusted *p*-value (**Fig. 5H**).

**Fig. 5.**
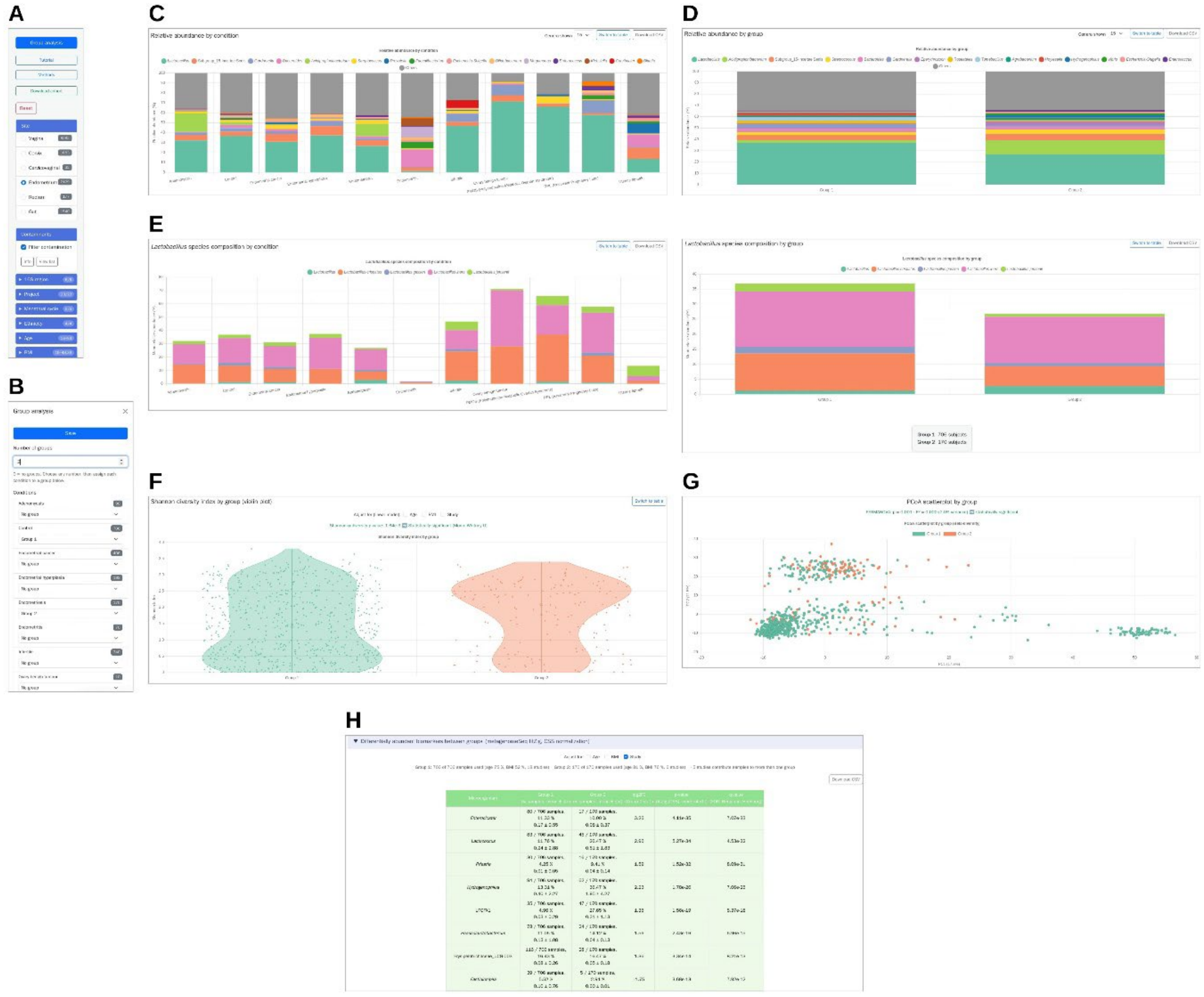
Analytics module of the ReproMB Atlas: endometrial samples from controls and women with endometriosis. Controls (Group 1; n = 706) and women with endometriosis (Group 2; n = 170). (**A**) Cohort filters, including the optional contaminant filter for low microbial biomass sites. (**B**) Assignment of clinical conditions to groups. (**C, D**) Relative abundance of the most abundant genera by condition (**C**) and by group (**D**). (**E**) *Lactobacillus* species-group composition by condition (left) and by group (right). (**F**) Alpha diversity: Shannon index per group (Mann–Whitney *U* test). (**G**) Beta diversity: principal coordinates analysis (PCoA) of Aitchison distances, with PERMANOVA. (**H**) Differentially abundant genera (metagenomeSeq fitZig on CSS-normalised counts, adjusted for study; Benjamini–Hochberg-adjusted q-values).

### *Search* module: taxon-centred search

The *Search* module addresses the reverse question. Given a genus and an anatomical site, it returns the mean relative abundance and detection prevalence of that genus in every clinical condition represented in the atlas, stratified both by condition and by study. This offers a rapid means of checking whether a taxon proposed as a marker in a single study behaves consistently across independent cohorts, and whether an apparent association is driven by one or a few contributing datasets (**Fig. 6A–B**).

**Fig. 6.**
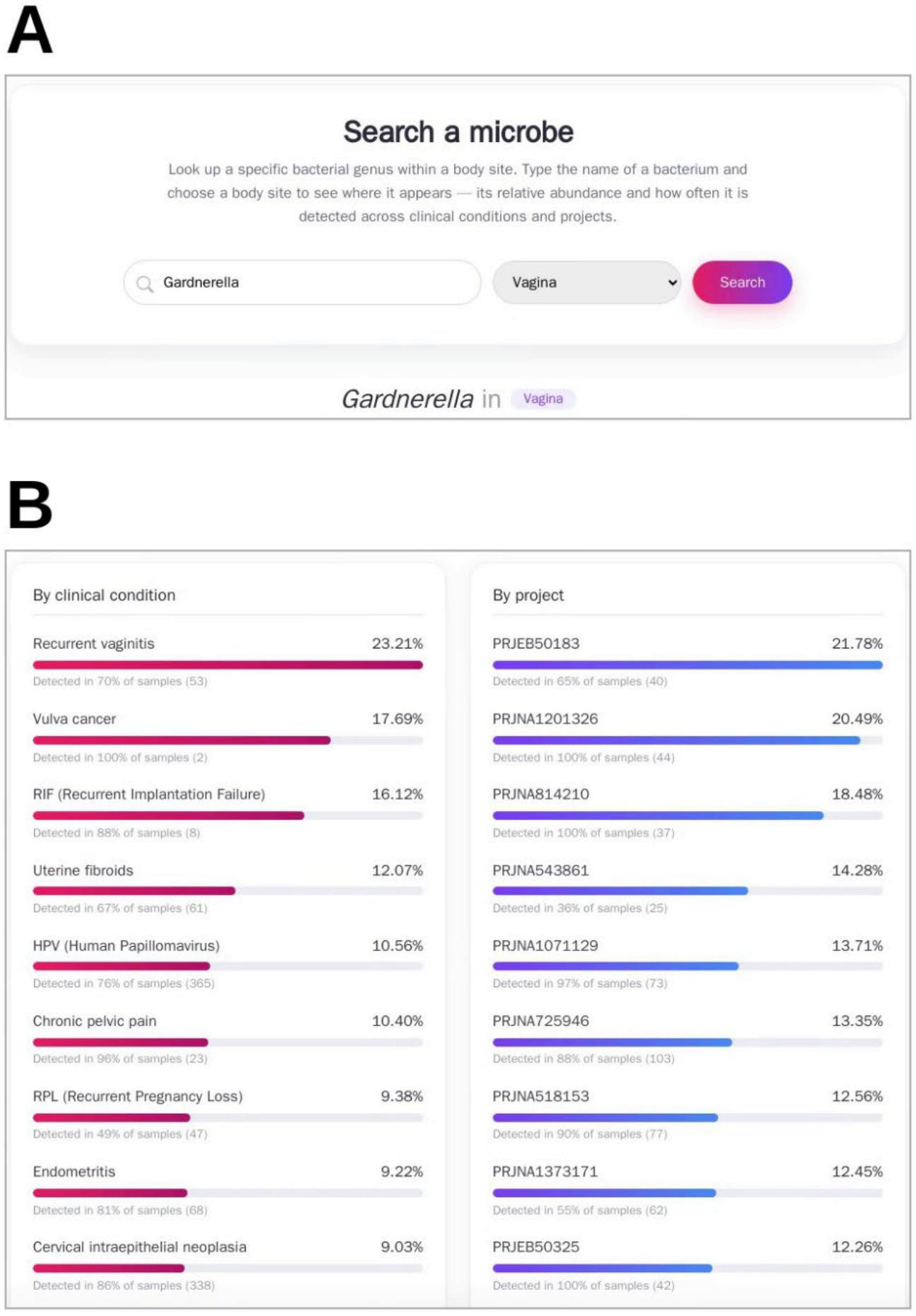
Search module of the ReproMB Atlas. (**A**) Query of a single genus (here, *Gardnerella*) in a selected anatomical site (e.g. vagina). (**B**) Mean relative abundance and detection prevalence of the genus in each clinical condition (left) and in each contributing project (right).

## Discussion

Research of the female reproductive tract microbiome has expanded rapidly over the past decade; however, the pace at which new associations are reported often exceeds the understanding of which of them are biologically meaningful, clinically relevant and reproducible across populations. By systematically identifying, uniformly reprocessing and integrating microbiome studies, we have created ‘ReproMB Atlas’ (https://repromb.ugr.es), the first open, online and interactive platform dedicated to multiple sites of the female reproductive tract and the gut. In its current release, the atlas brings together 13,243 samples from 85 studies, including 7,805 samples from control women and 5,438 from women with 21 gynaecological and reproductive conditions.

ReproMB Atlas is, first and foremost, a tool: an open, online and interactive environment in which researchers and clinicians can explore and analyse, rather than merely consult, the microbiome of the female reproductive tract and the gut. Our underlying aim was to assemble a reference microbiome cohorts for each anatomical site in the female gynaecological and reproductive health. Despite more than a decade of sequencing studies, what constitutes a core microbiome throughout the reproductive tract has not been established. Microbial communities in the vagina are well described as community state types, most of which are defined by the dominant *Lactobacillus* species, but their distribution differs between the ethnic groups [57] and shifts with physiological transitions such as hormonal changes and menopause [58]. For the upper reproductive tract, the existence and composition of a resident microbiome remain debated, with reports ranging from *Lactobacillus*-dominated endometrial communities associated with improved *in vitro* fertilisation (IVF) outcomes [59, 60] to *Bacteroides*-rich communities [61], low-level colonisation by vaginal species [62–64] and profiles dominated by genera that are also common reagent contaminants [65]. Much of this divergence reflects small, single-centre cohorts studied with different sampling procedures, hypervariable regions and analysis pipelines. By pooling uniformly reprocessed data across studies, countries and ethnicities, our atlas provides the sample size and diversity needed to begin identifying the core microbiomes in health and disease.

ReproMB Atlas complements the existing microbiome resources. General-purpose atlases such as mBodyMap (136 projects, 22 body sites, 56 diseases) include the reproductive tract, but their data are dominated by vaginal samples, with few upper reproductive tract samples or gynaecological conditions, and group comparisons were only planned at the time of publication [20]. More recently, BodyMeta, an expansion of the gutMEGA database, has compiled microbial profiles from 1,261 studies across 31 body sites and more than 1,800 pathological and physiological conditions [66], and PRIME has integrated 53,449 16S rRNA gene samples from 111 studies across 93 body sites with manually curated metadata [67]; however, like mBodyMap, both are general-purpose resources that are not tailored to the female reproductive tract. Other resources focus on mothers and infants (MAMI) [22], on microbial reads recovered from host RNA sequencing data, either across human diseases (MetaMap) [23] or in cancer and other diseased tissues (microbioTA) [21], or on microbial metabolites (MiMeDB) [68]. Further, the vaginal resources developed to date serve different purposes: VALENCIA classifies vaginal communities into community state types [69], VIRGO and VIRGO2 are gene catalogues for the functional annotation of the vaginal metagenomes [27, 70], Isala characterises the vaginal microbiome of a large citizen-science cohort of Belgian women [46], and DeepMPTB predicts preterm birth from vaginal shotgun metagenomic profiles using a deep neural network [71]. However, they are distributed as downloadable reference databases, command-line tools or a web-based prediction tool, or as a fixed catalogue of a single cohort, rather than as interactive platforms for data mining; none of them allows users to define and compare clinical groups, and all are restricted to one site, the vagina. Among vaginal resources, the only interactive web application that visualises uniformly processed 16S rRNA gene data is VMAP, uniting 3,880 vaginal samples from 1,402 pregnant women across 11 studies, thus focussing solely on the vagina at pregnancy [72].

The creating process of ReproMB Atlas demonstrated that defining microbial reference profiles for the reproductive tract requires the field to reconsider how the microbiome data are generated, described and shared. The biggest obstacle in developing the atlas was the lack of data availability. Of the 443 eligible reports identified through the systematic search, 81% could not be integrated: 70% lacked accessible raw sequencing data, 22% included samples that could not be correctly identified (sample identifier, study group, etc.), while 8% were excluded at technical validation, mainly due to several hypervariable regions sequenced together. Only 13.6% of the authors contacted, provided the data or metadata. This figure is in line with the 14% response rate reported in a cross-disciplinary study of ‘data availability upon request’ [73], and is consistent with evidence that the data sharing ‘on request’ is unreliable across scientific fields [74]. Our experience therefore confirms that statement such as ‘data available upon reasonable request’ do not, in practice, guarantee access to the data and should not be regarded as a valid data availability policy. The second issue concerns the metadata. Variables essential for interpretation, such as menstrual cycle phase, hormonal contraception, antibiotic use, parity and menopausal status, were reported inconsistently or were missing, and even basic variables such as age, BMI and ethnicity required extensive harmonisation. The next issue raised is the methodology. Studies targeted seven different hypervariable regions of the 16S rRNA gene, and only 38% of the included studies reported negative controls, mostly laboratory reagent controls (DNA extraction and PCR blanks) rather than sampling controls, although both are strongly recommended for low microbial biomass niches [32, 54]. As control sequences were rarely deposited, ReproMB Atlas instead offers an optional watchlist of common reagent and laboratory contaminants. We do not raise these points to criticise individual studies, as many studies predate current data-sharing expectations, but stress that unified criteria are clearly needed. In line with the FAIR (Findable, Accessible, Interoperable and Reusable) principles [75], reproductive microbiome studies should, at minimum, deposit raw reads at publication with sample-level metadata linked to accession numbers, report a common core of clinical variables including menstrual cycle phase and hormonal status, document primers and targeted region, and sequence and deposit negative controls. ReproMB Atlas supports this shift by offering a harmonised vocabulary that future studies can adopt and by providing an immediate return on shared data through reuse and citation.

Some limitations, nevertheless, should be considered when using the ReproMB Atlas. Its content reflects the availability and reporting quality of the source studies: retrospective harmonisation was limited by the accuracy and annotation depth of publicly deposited clinical metadata, and some conditions are currently represented by few studies. Although uniform reprocessing removes the heterogeneity introduced by divergent bioinformatic pipelines, differences in sampling, DNA extraction, targeted hypervariable region and sequencing platform persist; the platform therefore allows users to filter and stratify cohorts by the region and project and to include the source study as a covariate in differential abundance and alpha diversity analyses. In the low microbial biomass sites, results require contaminant-aware interpretation, which is supported by the optional contaminant watchlist in our atlas. Finally, associations identified within the platform are exploratory and should be validated further.

Altogether, ReproMB Atlas is designed to grow and to be up-to-date. As a living resource, the atlas will be continuously updated, with a new release planned every 6 months. As sufficient data become available, upcoming releases will add further anatomical sites, including the Fallopian tubes, ovaries, urine and oral cavity. Further conditions will also be incorporated, including sexually transmitted infections, bacterial vaginosis, pregnancy conditions and microbiome studies in men. Regardlessly, the next major step will be the inclusion of multi-region 16S rRNA gene datasets, and the integration of the whole-metagenome sequencing data, given the growing number of vaginal and gut metagenomic studies; this will deepen the detection resolution to species level and to other microorganisms beyond bacteria such as viruses, fungi, archaea and other microeukaryotes with the potential for functional profiling, being in line with current priorities to move microbiome research towards understanding functions [76]. Future development will focus on a data space that keeps the use of the data traceable, so that the analyses most often run on the atlas can be recorded and explored by other users, eventually through natural language queries. Within the atlas activity, researchers are encouraged to contribute with raw sequencing data and sample-level metadata from their eligible studies by contacting the ReproMB Atlas team.

## Conclusions

ReproMB Atlas provides an open, online and interactive tool dedicated to the mining microbiome of the female reproductive tract and the gut in gynaecological and reproductive health and disease. By uniformly reprocessing raw data from independent studies (currently 13,243 samples) and allowing users to define, compare and analyse custom cohorts selected from the samples already integrated in the atlas, it turns a fragmented literature into a single, reusable and transparent analytical framework and takes a first step towards identifying the core microbiome of each reproductive site and the gut. We anticipate that ReproMB Atlas will serve both as a reference for each site and as a first-pass screen for microbe–disease associations, which can then be prioritised for validation as diagnostic or therapeutic targets. ReproMB Atlas is aimed to grow with the field and contribute to the development of improved reproductive and gynaecological health.

## Supporting information

Studies included

## List of abbreviations

ASV: Amplicon sequence variant
BMI: Body mass index
CNGB: China National GeneBank
CSS: Cumulative-sum scaling
ENA: European Nucleotide Archive
FAIR: Findable, Accessible, Interoperable and Reusable
FDR: False discovery rate
GSA: Genome Sequence Archive
GTDB: Genome Taxonomy Database
HMP: Human Microbiome Project
IVF: In vitro fertilisation
NCBI: National Center for Biotechnology Information
NGDC: National Genomics Data Center
NODE: National Omics Data Encyclopedia
PCoA: Principal coordinates analysis
PERMANOVA: Permutational multivariate analysis of variance
PMOS: Polyendocrine metabolic ovarian syndrome
PRISMA: Preferred Reporting Items for Systematic Reviews and Meta-Analyses
PRISMA-LSR: PRISMA extension for living Systematic Reviews
RIF: Recurrent implantation failure
SD: Standard deviation
SRA: Sequence Read Archive
UGR: University of Granada
UMAP: Uniform manifold approximation and projection

## Declarations

### Ethics approval and consent to participate

This study did not involve the recruitment of participants or the collection of new samples or clinical data. It was based exclusively on previously published raw sequencing data available in public repositories and on data shared by the authors of the original studies, all of which were analysed in de-identified form. Therefore, no additional ethical approval or consent to participate was required for this study.

## Consent for publication

Not applicable.

## Availability of data and materials

The ReproMB Atlas is freely accessible at https://repromb.ugr.es. The raw sequencing data analysed in this study are publicly available in the NCBI Sequence Read Archive, the European Nucleotide Archive, the Genome Sequence Archive (NGDC), the China National GeneBank (CNGB), and the National Omics Data Encyclopedia (NODE) under the accession numbers listed in **Additional file 4: Table S5**. For several studies, the original authors deposited or corrected the raw data or provided missing sample-level metadata upon our request. The web platform is deployed at https://repromb.ugr.es. The code of the processing pipeline is publicly available at https://github.com/ReproMB/Atlas-Pipeline under the MIT licence, and the curated atlas tables have been deposited in Zenodo [77] under a CC BY 4.0 licence (https://doi.org/10.5281/zenodo.24304192).

## Authors’ contributions

Conceptualisation: LJH, SA; Methodology: IGV, IL-B, BAF, BJ, VA, SZ, CY, CMT, ES-E, AR-S, IP-P, AG, FMO, IR, LJH, SA; Software: IGV, BJ, VA, AG, FMO, LJH; Validation: IGV, IL-B, BJ, VA, FMO, LJH; Formal analysis: IGV, BJ, VA, AG, FMO, LJH; Investigation: IGV, IL-B, BAF; Resources: LJH, SA; Data curation: IGV, IL-B, BAF, BJ, VA, FMO, LJH; Data interpretation: IGV, IL-B, AS, CS, SA; Writing – original draft: IGV, IL-B, LJH, SA; Writing – review and editing: all authors; Visualisation: IGV, IL-B, BAF; Supervision: LJH, SA; Project administration: LJH, SA; Funding acquisition: LJH, SA. All authors read and approved the final manuscript.

## Acknowledgements

The authors are grateful to all authors who shared raw data and metadata in response to our requests, and to the AIBioMed research group and the Research Centre for Information and Communications Technologies (University of Granada, Spain), for hosting and technical support of the platform. This work is part of a PhD thesis conducted in Biomedicine Doctoral Studies at the University of Granada, Spain.

## Supplementary Information

**Additional file 1** (.mp4). Video abstract. A 110-second video abstract presents the ReproMB Atlas and demonstrates its freely accessible, online and interactive platform (https://repromb.ugr.es).

**Additional file 2** (.pdf). Supplementary tables. Table S1. List of gynaecological and reproductive conditions, with the names of the items as they appear on the website. Table S2. Search terms used in the systematic literature search. Table S3. Curated consensus list of contaminant taxa. Table S4. Preferred Reporting Items for Systematic Reviews and Meta-Analyses extension for Living Systematic Reviews (PRISMA-LSR) checklist.

**Additional file 3** (.docx). Extended Methods. Technical implementation of the ReproMB Atlas web platform: architecture, data layer, analysis server, web client, deployment, and operation and quality assurance.

**Additional file 4** (.docx). Table S5. Studies included in the ReproMB Atlas. Number of samples contributed to each anatomical site is highlighted.

## References

1. McKinsey Health Institute, World Economic Forum. Closing the women’s health gap: a $1 trillion opportunity to improve lives and economies. 2024. https://www.weforum.org/publications/closing-the-women-s-health-gap-a-1-trillion-opportunity-to-improve-lives-and-economies/. Accessed 2 Nov 2026.

2. World Health Organization. Endometriosis. 2025. https://www.who.int/news-room/fact-sheets/detail/endometriosis. Accessed 2 Nov 2026.

3. World Health Organization. Polycystic ovary syndrome. 2026. https://www.who.int/news-room/fact-sheets/detail/polycystic-ovary-syndrome. Accessed 2 Nov 2026.

4. World Health Organization. 1 in 6 people globally affected by infertility: WHO. 2023. https://www.who.int/news/item/04-04-2023-1-in-6-people-globally-affected-by-infertility. Accessed 2 Nov 2026.

5. Bray F, Laversanne M, Sung H, Ferlay J, Siegel RL, Soerjomataram I, et al. Global cancer statistics 2022: GLOBOCAN estimates of incidence and mortality worldwide for 36 cancers in 185 countries. CA Cancer J Clin. 2024;74:229–63. 10.3322/caac.21834

6. Quenby S, Gallos ID, Dhillon-Smith RK, Podesek M, Stephenson MD, Fisher J, et al. Miscarriage matters: the epidemiological, physical, psychological, and economic costs of early pregnancy loss. Lancet. 2021;397:1658–67. 10.1016/S0140-6736(21)00682-6

7. Ohuma EO, Moller AB, Bradley E, Chakwera S, Hussain-Alkhateeb L, Lewin A, et al. National, regional, and global estimates of preterm birth in 2020, with trends from 2010: a systematic analysis. Lancet. 2023;402:1261–71. 10.1016/S0140-6736(23)00878-4

8. Ata B, Yildiz S, Turkgeldi E, Pérez Brocal V, Dinleyici EC, Moya A, et al. The Endobiota Study: comparison of vaginal, cervical and gut microbiota between women with stage 3/4 endometriosis and healthy controls. Sci Rep. 2019;9:2204. 10.1038/s41598-019-39700-6

9. Wei Y, Tan H, Yang R, Yang F, Liu D, Huang B, et al. Gut dysbiosis-derived β-glucuronidase promotes the development of endometriosis. Fertil Steril. 2023;120:682–94. 10.1016/j.fertnstert.2023.03.032

10. Facciotti F, Di Stefano G, Maragno P, Ferraro C, Dridi D, Somigliana E, et al. Microbiome dysbiosis and endometriosis: a systematic scoping review of current literature and knowledge gaps. Hum Reprod Open. 2025;2025:hoaf061. 10.1093/hropen/hoaf061

11. Sola-Leyva A, Pérez-Prieto I, Molina NM, Vargas E, Ruiz-Durán S, Leonés-Baños I, et al. Microbial composition across body sites in polycystic ovary syndrome: a systematic review and meta-analysis. Reprod Biomed Online. 2023;47:129–50. 10.1016/j.rbmo.2023.03.016

12. Pérez-Prieto I, Rodríguez-Santisteban A, Altmäe S. Beyond the reproductive tract: gut microbiome and its influence on gynecological health. Curr Opin Obstet Gynecol. 2024;36:134–47. 10.1097/GCO.0000000000000952

13. Pérez-Prieto I, Vargas E, Salas-Espejo E, Lüll K, Canha-Gouveia A, Antequera Pérez L, et al. Gut microbiome in endometriosis: a cohort study on 1000 individuals. BMC Med. 2024;22:294. 10.1186/s12916-024-03503-y

14. Hu S, Ding Q, Zhang W, Kang M, Ma J, Zhao L. Gut microbial beta-glucuronidase: a vital regulator in female estrogen metabolism. Gut Microbes. 2023;15:2236749. 10.1080/19490976.2023.2236749

15. Kim N, Yang C. Butyrate as a potential modulator in gynecological disease progression. Nutrients. 2024;16:4196. 10.3390/nu16234196

16. Molina NM, Sola-Leyva A, Saez-Lara MJ, Plaza-Diaz J, Tubić-Pavlović A, Romero B, et al. New opportunities for endometrial health by modifying uterine microbial composition: present or future? Biomolecules. 2020;10:593. 10.3390/biom10040593

17. Gilbert JA, Azad MB, Bäckhed F, Blaser MJ, Byndloss M, Chiu CY, et al. Clinical translation of microbiome research. Nat Med. 2025;31:1099–113. 10.1038/s41591-025-03615-9

18. Hiratsuka D, Matsuo M, Hirota Y. The reproductive tract microbiome and female fertility: dysbiosis, disease links, and emerging therapeutic strategies. Fertil Steril. 2026;125:574–82. 10.1016/j.fertnstert.2026.01.010

19. Human Microbiome Project Consortium. Structure, function and diversity of the healthy human microbiome. Nature. 2012;486:207–14. 10.1038/nature11234

20. Jin H, Hu G, Sun C, Duan Y, Zhang Z, Liu Z, et al. mBodyMap: a curated database for microbes across human body and their associations with health and diseases. Nucleic Acids Res. 2022;50:D808–16. 10.1093/nar/gkab973

21. Wang P, Zhang S, He G, Du M, Qi C, Liu R, et al. microbioTA: an atlas of the microbiome in multiple disease tissues of Homo sapiens and Mus musculus. Nucleic Acids Res. 2023;51:D1345–52. 10.1093/nar/gkac851

22. Zhou T, Xiao L, Zuo Z, Zhao F. MAMI: a comprehensive database of mother-infant microbiome and probiotic resources. Nucleic Acids Res. 2024;52:D738–46. 10.1093/nar/gkad813

23. Simon LM, Karg S, Westermann AJ, Engel M, Elbehery AHA, Hense B, et al. MetaMap: an atlas of metatranscriptomic reads in human disease-related RNA-seq data. Gigascience. 2018;7:giy070. 10.1093/gigascience/giy070

24. Liu C, Wang X, Zhang Z, Wang W, Wang T, Zhao Y, et al. GMrepo v3: a curated human gut microbiome database with expanded disease coverage and enhanced cross-dataset biomarker analysis. Nucleic Acids Res. 2026;54:D734–42. 10.1093/nar/gkaf1190

25. Ji X, Qian Q, Zhang H, Cai Q, Zhang K, Xiao J, et al. ResMicroDb: a comprehensive database and analysis platform for the human respiratory microbiome. Nucleic Acids Res. 2026;54:D858–70. 10.1093/nar/gkaf1194

26. Agostinetto G, Bozzi D, Porro D, Casiraghi M, Labra M, Bruno A. SKIOME Project: a curated collection of skin microbiome datasets enriched with study-related metadata. Database (Oxford). 2022;2022:baac033. 10.1093/database/baac033

27. France MT, Chaudry I, Rutt L, Quain M, Shirtliff B, McComb E, et al. VIRGO2: an enhanced gene catalog of the vaginal microbiome provides insights into its functional and ecology complexity. Nat Commun. 2026;17:449. 10.1038/s41467-025-67136-2

28. Crestani B, Uccella S, Pavone M, Barra F, Baggio S, Ceccaroni M, et al. Gut microbiota alterations and reproductive tract dysbiosis in endometriosis: a systematic review. Medicina (Kaunas). 2026;62:351. 10.3390/medicina62020351

29. García-Peñarrubia P, Ruiz-Alcaraz AJ, Martínez-Esparza M, Marín P, Machado-Linde F. Hypothetical roadmap towards endometriosis: prenatal endocrine-disrupting chemical pollutant exposure, anogenital distance, gut-genital microbiota and subclinical infections. Hum Reprod Update. 2020;26:214–46. 10.1093/humupd/dmz044

30. Munyoki SK, Vukmer N, Rios JM, Kallen A, Jašarević E. From gut to gamete: how the microbiome influences fertility and preconception health. Microbiome. 2025;13:195. 10.1186/s40168-025-02230-7

31. Rahou I, Gehrmann T, Ahannach S, Allonsius CN, De Boeck I, Van Rillaer T, et al. Citizen science reveals comorbidities in endometriosis with no shift in vaginal microbiome composition. NPJ Womens Health. 2026;4:28. 10.1038/s44294-026-00144-9

32. Eisenhofer R, Minich JJ, Marotz C, Cooper A, Knight R, Weyrich LS. Contamination in low microbial biomass microbiome studies: issues and recommendations. Trends Microbiol. 2019;27:105–17. 10.1016/j.tim.2018.11.003

33. Fierer N, Leung PM, Lappan R, Eisenhofer R, Ricci F, Holland SI, et al. Guidelines for preventing and reporting contamination in low-biomass microbiome studies. Nat Microbiol. 2025;10:1570–80. 10.1038/s41564-025-02035-2

34. Molina NM, Sola-Leyva A, Haahr T, Aghajanova L, Laudanski P, Castilla JA, et al. Analysing endometrial microbiome: methodological considerations and recommendations for good practice. Hum Reprod. 2021;36:859–79. 10.1093/humrep/deab009

35. Page MJ, McKenzie JE, Bossuyt PM, Boutron I, Hoffmann TC, Mulrow CD, et al. The PRISMA 2020 statement: an updated guideline for reporting systematic reviews. BMJ. 2021;372:n71. 10.1136/bmj.n71

36. Akl EA, Khabsa J, Iannizzi C, Piechotta V, Kahale LA, Barker JM, et al. Extension of the PRISMA 2020 statement for living systematic reviews (PRISMA-LSR): checklist and explanation. BMJ. 2024;387:e079183. 10.1136/bmj-2024-079183

37. Wohlin C. Guidelines for snowballing in systematic literature studies and a replication in software engineering. In: Proceedings of the International Conference on Evaluation and Assessment in Software Engineering (EASE 2014). New York: ACM; 2014. 10.1145/2601248.2601268

38. Di Tommaso P, Chatzou M, Floden EW, Prieto Barja P, Palumbo E, Notredame C. Nextflow enables reproducible computational workflows. Nat Biotechnol. 2017;35:316–9. 10.1038/nbt.3820

39. Bolyen E, Rideout JR, Dillon MR, Bokulich NA, Abnet CC, Al-Ghalith GA, et al. Reproducible, interactive, scalable and extensible microbiome data science using QIIME 2. Nat Biotechnol. 2019;37:852–7. 10.1038/s41587-019-0209-9

40. Callahan BJ, McMurdie PJ, Rosen MJ, Han AW, Johnson AJ, Holmes SP. DADA2: high-resolution sample inference from Illumina amplicon data. Nat Methods. 2016;13:581–3. 10.1038/nmeth.3869

41. Martin M. Cutadapt removes adapter sequences from high-throughput sequencing reads. EMBnet J. 2011;17:10–2. 10.14806/ej.17.1.200

42. Amir A, McDonald D, Navas-Molina JA, Kopylova E, Morton JT, Zech Xu Z, et al. Deblur rapidly resolves single-nucleotide community sequence patterns. mSystems. 2017;2:e00191–16. 10.1128/mSystems.00191-16

43. Bokulich NA, Kaehler BD, Rideout JR, Dillon M, Bolyen E, Knight R, et al. Optimizing taxonomic classification of marker-gene amplicon sequences with QIIME 2’s q2-feature-classifier plugin. Microbiome. 2018;6:90. 10.1186/s40168-018-0470-z

44. Quast C, Pruesse E, Yilmaz P, Gerken J, Schweer T, Yarza P, et al. The SILVA ribosomal RNA gene database project: improved data processing and web-based tools. Nucleic Acids Res. 2013;41:D590–6. 10.1093/nar/gks1219

45. Robeson MS 2nd, O’Rourke DR, Kaehler BD, Ziemski M, Dillon MR, Foster JT, et al. RESCRIPt: reproducible sequence taxonomy reference database management. PLoS Comput Biol. 2021;17:e1009581. 10.1371/journal.pcbi.1009581

46. Lebeer S, Ahannach S, Gehrmann T, Wittouck S, Eilers T, Oerlemans E, et al. A citizen-science-enabled catalogue of the vaginal microbiome and associated factors. Nat Microbiol. 2023;8:2183–95. 10.1038/s41564-023-01500-0

47. Parks DH, Chuvochina M, Waite DW, Rinke C, Skarshewski A, Chaumeil PA, et al. A standardized bacterial taxonomy based on genome phylogeny substantially revises the tree of life. Nat Biotechnol. 2018;36:996–1004. 10.1038/nbt.4229

48. Zheng J, Wittouck S, Salvetti E, Franz CMAP, Harris HMB, Mattarelli P, et al. A taxonomic note on the genus Lactobacillus: description of 23 novel genera, emended description of the genus Lactobacillus Beijerinck 1901, and union of Lactobacillaceae and Leuconostocaceae. Int J Syst Evol Microbiol. 2020;70:2782–858. 10.1099/ijsem.0.004107

49. Aton M, McDonald D, Cañardo Alastuey J, Azom R, Batra P, Bezshapkin V, et al. Scikit-bio: a fundamental Python library for biological omic data analysis. Nat Methods. 2026;23:274–6. 10.1038/s41592-025-02981-z

50. Paulson JN, Stine OC, Bravo HC, Pop M. Differential abundance analysis for microbial marker-gene surveys. Nat Methods. 2013;10:1200–2. 10.1038/nmeth.2658

51. Ritchie ME, Phipson B, Wu D, Hu Y, Law CW, Shi W, et al. limma powers differential expression analyses for RNA-sequencing and microarray studies. Nucleic Acids Res. 2015;43:e47. 10.1093/nar/gkv007

52. Anderson MJ. A new method for non-parametric multivariate analysis of variance. Austral Ecol. 2001;26:32–46. 10.1111/j.1442-9993.2001.01070.pp.x

53. McInnes L, Healy J, Saul N, Großberger L. UMAP: Uniform Manifold Approximation and Projection. J Open Source Softw. 2018;3:861. 10.21105/joss.00861

54. Salter SJ, Cox MJ, Turek EM, Calus ST, Cookson WO, Moffatt MF, et al. Reagent and laboratory contamination can critically impact sequence-based microbiome analyses. BMC Biol. 2014;12:87. 10.1186/s12915-014-0087-z

55. Agudelo J, Miller AW. Impact of study design, contamination, and data characteristics on results and interpretation of microbiome studies. mSystems. 2025;10:e00408–25. 10.1128/msystems.00408-25

56. Gloor GB, Macklaim JM, Pawlowsky-Glahn V, Egozcue JJ. Microbiome datasets are compositional: and this is not optional. Front Microbiol. 2017;8:2224. 10.3389/fmicb.2017.02224

57. Ravel J, Gajer P, Abdo Z, Schneider GM, Koenig SS, McCulle SL, et al. Vaginal microbiome of reproductive-age women. Proc Natl Acad Sci U S A. 2011;108 Suppl 1:4680–7. 10.1073/pnas.1002611107

58. Brotman RM, Shardell MD, Gajer P, Fadrosh D, Chang K, Silver MI, et al. Association between the vaginal microbiota, menopause status, and signs of vulvovaginal atrophy. Menopause. 2014;21:450–8. 10.1097/GME.0b013e3182a4690b

59. Moreno I, Codoñer FM, Vilella F, Valbuena D, Martinez-Blanch JF, Jimenez-Almazán J, et al. Evidence that the endometrial microbiota has an effect on implantation success or failure. Am J Obstet Gynecol. 2016;215:684–703. 10.1016/j.ajog.2016.09.075

60. Moreno I, Garcia-Grau I, Perez-Villaroya D, Gonzalez-Monfort M, Bahçeci M, Barrionuevo MJ, et al. Endometrial microbiota composition is associated with reproductive outcome in infertile patients. Microbiome. 2022;10:1. 10.1186/s40168-021-01184-w

61. Verstraelen H, Vilchez-Vargas R, Desimpel F, Jauregui R, Vankeirsbilck N, Weyers S, et al. Characterisation of the human uterine microbiome in non-pregnant women through deep sequencing of the V1-2 region of the 16S rRNA gene. PeerJ. 2016;4:e1602. 10.7717/peerj.1602

62. Mitchell CM, Haick A, Nkwopara E, Garcia R, Rendi M, Agnew K, et al. Colonization of the upper genital tract by vaginal bacterial species in nonpregnant women. Am J Obstet Gynecol. 2015;212:611.e1–9. 10.1016/j.ajog.2014.11.043

63. Canha-Gouveia A, Tenorio CM, Rööp T, Kõljalg S, Smidt I, Sepp E, et al. Assessing endometrial microbiota in endometriosis: culturomics and sequencing analysis of receptive-phase tissue. Curr Res Microb Sci. 2026;10:100593. 10.1016/j.crmicr.2026.100593

64. Sola-Leyva A, Pérez-Prieto I, Canha-Gouveia A, Salas-Espejo E, Molina NM, Vargas E, et al. Comprehensive 16S rRNA gene sequencing and meta-transcriptomic analyses of the female reproductive tract microbiota: two molecular profiles with different messages. Hum Reprod Open. 2026;2026:hoag001. 10.1093/hropen/hoag001

65. Winters AD, Romero R, Gervasi MT, Gomez-Lopez N, Tran MR, Garcia-Flores V, et al. Does the endometrial cavity have a molecular microbial signature? Sci Rep. 2019;9:9905. 10.1038/s41598-019-46173-0

66. Zhang D, Hu J, Gu B, Cao B, Lu J, Chen Q, et al. BodyMeta: a comprehensive database for microbes under various pathological and physiological conditions. Comput Struct Biotechnol J. 2025;27:3685–92. 10.1016/j.csbj.2025.08.002

67. Zhang Z, Zhao H, Wang T. PRIME: a database for 16S rRNA microbiome data with phenotypic reference and comprehensive metadata. Nucleic Acids Res. 2026;54:D255–63. 10.1093/nar/gkaf1057

68. Wishart DS, Oler E, Peters H, Guo A, Girod S, Han S, et al. MiMeDB: the Human Microbial Metabolome Database. Nucleic Acids Res. 2023;51:D611–20. 10.1093/nar/gkac868

69. France MT, Ma B, Gajer P, Brown S, Humphrys MS, Holm JB, et al. VALENCIA: a nearest centroid classification method for vaginal microbial communities based on composition. Microbiome. 2020;8:166. 10.1186/s40168-020-00934-6

70. Ma B, France MT, Crabtree J, Holm JB, Humphrys MS, Brotman RM, et al. A comprehensive non-redundant gene catalog reveals extensive within-community intraspecies diversity in the human vagina. Nat Commun. 2020;11:940. 10.1038/s41467-020-14677-3

71. Chakoory O, Barra V, Rochette E, Blanchon L, Sapin V, Merlin E, et al. DeepMPTB: a vaginal microbiome-based deep neural network as artificial intelligence strategy for efficient preterm birth prediction. Biomark Res. 2024;12:25. 10.1186/s40364-024-00557-1

72. Parraga-Leo A, Oskotsky TT, Oskotsky B, Wibrand C, Roldan A, Tang AS, et al. VMAP: Vaginal Microbiome Atlas during Pregnancy. JAMIA Open. 2024;7:ooae099. 10.1093/jamiaopen/ooae099

73. Gabelica M, Bojčić R, Puljak L. Many researchers were not compliant with their published data sharing statement: a mixed-methods study. J Clin Epidemiol. 2022;150:33–41. 10.1016/j.jclinepi.2022.05.019

74. Tedersoo L, Küngas R, Oras E, Köster K, Eenmaa H, Leijen Ä, et al. Data sharing practices and data availability upon request differ across scientific disciplines. Sci Data. 2021;8:192. 10.1038/s41597-021-00981-0

75. Wilkinson MD, Dumontier M, Aalbersberg IJ, Appleton G, Axton M, Baak A, et al. The FAIR Guiding Principles for scientific data management and stewardship. Sci Data. 2016;3:160018. 10.1038/sdata.2016.18

76. Blaser MJ, Bushman FD, Dominguez-Bello MG, Elinav E, Khare S, Knight R, et al. The human microbiome and chronic disease: ten strategic priorities for research and public health. Nat Med. 2026. 10.1038/s41591-026-04730-x

77. Garach I, Leonés-Baños I, Folch BA, Jalón B, Abad V, Zhou S, et al. ReproMB Atlas: curated atlas tables, release 2026.11. Zenodo. 2026. 10.5281/zenodo.24304192

