## Supplementary tables for "ReproMB Atlas: a web-based tool for mining the female reproductive tract and the gut microbiomes"

### Additional file 2

**Table S1.** List of gynaecological and reproductive conditions, with the names of the items as they appear in the website (https://repromb.ugr.es).

| Condition (as displayed on the website) | Total | Vagina | Endometrium | Gut | Rectum | Cervix | Cervicovaginal |
|---|---|---|---|---|---|---|---|
| Control | 7,805 | 5,662 | 719 | 817 | 44 | 531 | 32 |
| Infertile | 1,189 | 707 | 342 | – | – | 140 | – |
| Endometrial cancer | 717 | 166 | 419 | 118 | – | 14 | – |
| Endometriosis | 579 | 176 | 170 | 68 | 86 | 79 | – |
| PMOS (Polyendocrine metabolic ovarian syndrome) | 515 | 206 | 43 | 266 | – | – | – |
| Cervical intraepithelial neoplasia | 457 | 338 | – | – | – | 119 | – |
| HPV (Human Papillomavirus) | 454 | 365 | – | – | – | 89 | – |
| Menopause | 244 | 143 | – | 101 | – | – | – |
| Endometrial hyperplasia | 219 | 10 | 192 | 15 | – | 2 | – |
| Cervical cancer | 204 | 190 | – | 14 | – | – | – |
| Uterine fibroids* | 149 | 61 | 29 | – | 25 | 34 | – |
| Adenomyosis | 156 | 33 | 90 | – | – | 33 | – |
| Endometritis | 138 | 68 | 70 | – | – | – | – |
| Ovarian cancer | 101 | 2 | – | 60 | – | 39 | – |
| RPL (Recurrent Pregnancy Loss) | 92 | 47 | 45 | – | – | – | – |
| Recurrent vaginitis | 53 | 53 | – | – | – | – | – |
| Ovary benign tumour | 47 | 14 | 10 | 20 | – | 3 | – |
| Chronic pelvic pain | 45 | 23 | – | – | 22 | – | – |
| Unexplained spontaneous miscarriage | 41 | – | – | 41 | – | – | – |
| RIF (Recurrent Implantation Failure) | 18 | 8 | – | 10 | – | – | – |
| Unexplained infertility | 18 | 8 | – | 10 | – | – | – |
| Vulva cancer | 2 | 2 | – | – | – | – | – |
| **Total** | **13,243** | **8,282** | **2,129** | **1,540** | **177** | **1,083** | **32** |

*Myoma and uterine fibroids were both used as search terms to capture differences in terminology across studies, and were unified as uterine fibroids in the ReproMB Atlas. Endometrial polyps and ovarian insufficiency are not currently represented, as no integrated study included these conditions. The atlas currently comprises controls and 21 conditions; vulvar cancer is represented by two vaginal samples from an integrated study of gynaecological cancers. –, no samples.

**Table S2.** Search terms used in systematic literature search.

Database: PubMed. Search period: 2007 to 4 July 2026. Search field: Title/Abstract.

| **GUT (n = 1,232)** |
| --- |
| **Exposure** |
| ("polycystic ovary syndrome"[Title/Abstract] OR "PCOS"[Title/Abstract] OR "endometriosis"[Title/Abstract] OR myoma*[Title/Abstract] OR uterine fibroid*[Title/Abstract] OR "uterine cancer"[Title/Abstract] OR "endometrial cancer"[Title/Abstract] OR "ovarian cancer"[Title/Abstract] OR "infertility"[Title/Abstract] OR "recurrent implantation failure" OR "RIF" [Title/Abstract] OR "miscarriage"[Title/Abstract] OR “genital”[Title/Abstract] OR "endometritis"[Title/Abstract] OR “adenomyosis”[Title/Abstract] OR “menopause”[Title/Abstract] OR “cervical cancer”[Title/Abstract]) |
| **Outcomes** |
| ("gut microbiome"[Title/Abstract] OR "gut microbiota"[Title/Abstract] OR "gut flora"[Title/Abstract] OR "gut microflora"[Title/Abstract] OR "gut microorganism*"[Title/Abstract] OR gut bacteria*[Title/Abstract] OR "gut microbes"[Title/Abstract] OR "gut microbial community"[Title/Abstract] OR "gut virome"[Title/Abstract] OR “estrobolome”[Title/Abstract] ) |

| **RECTUM (n = 80)** |
| --- |
| **Exposure** |
| ("polycystic ovary syndrome"[Title/Abstract] OR "PCOS"[Title/Abstract] OR "endometriosis"[Title/Abstract] OR myoma*[Title/Abstract] OR uterine fibroid*[Title/Abstract] OR "uterine cancer"[Title/Abstract] OR "endometrial cancer"[Title/Abstract] OR "ovarian cancer"[Title/Abstract] OR "infertility"[Title/Abstract] OR "recurrent implantation failure" OR "RIF" [Title/Abstract] OR "miscarriage"[Title/Abstract] OR “genital”[Title/Abstract] OR "endometritis"[Title/Abstract] OR “adenomyosis”[Title/Abstract] OR “menopause”[Title/Abstract] OR “cervical cancer”[Title/Abstract]) |
| **Outcomes** |
| ("rectal microbiome"[Title/Abstract] OR "rectal microbiota"[Title/Abstract] OR "rectal flora"[Title/Abstract] OR "rectal microflora"[Title/Abstract] OR "rectal microorganism*"[Title/Abstract] OR rectal bacteria*[Title/Abstract] OR "rectal microbes"[Title/Abstract] OR "rectal microbial community"[Title/Abstract] OR "rectal virome"[Title/Abstract] OR “estrobolome”[Title/Abstract]) |

#### VAGINA (n = 1,344)

**Exposure**

("polycystic ovary syndrome"[Title/Abstract] OR "PCOS"[Title/Abstract] OR "endometriosis"[Title/Abstract] OR myoma*[Title/Abstract] OR uterine fibroid*[Title/Abstract] OR "uterine cancer"[Title/Abstract] OR "endometrial cancer"[Title/Abstract] OR "ovarian cancer"[Title/Abstract] OR "infertility"[Title/Abstract] OR "recurrent implantation failure" OR "RIF" [Title/Abstract] OR "miscarriage"[Title/Abstract] OR “genital”[Title/Abstract] OR "endometritis"[Title/Abstract] OR “adenomyosis”[Title/Abstract] OR “menopause”[Title/Abstract] OR “cervical cancer”[Title/Abstract])

**Outcomes**

("vaginal microbiome"[Title/Abstract] OR "vaginal microbiota"[Title/Abstract] OR "vaginal flora"[Title/Abstract] OR "vaginal microflora"[Title/Abstract] OR "vaginal microorganism*"[Title/Abstract] OR "vaginal bacteria"[Title/Abstract] OR "vaginal microbes"[Title/Abstract] OR "vaginal microbial community"[Title/Abstract] OR "vaginal virome"[Title/Abstract] OR “genital microbiome"[Title/Abstract] OR "genital microbiota"[Title/Abstract] OR "genital flora"[Title/Abstract] OR "genital microflora"[Title/Abstract] OR "genital microorganism*"[Title/Abstract] OR "genital bacteria"[Title/Abstract] OR "genital microbes"[Title/Abstract] OR "genital microbial community"[Title/Abstract] OR "genital virome"[Title/Abstract])

#### CERVICO-VAGINAL (n = 156)

**Exposure**

("polycystic ovary syndrome"[Title/Abstract] OR "PCOS"[Title/Abstract] OR "endometriosis"[Title/Abstract] OR myoma*[Title/Abstract] OR uterine fibroid*[Title/Abstract] OR "uterine cancer"[Title/Abstract] OR "endometrial cancer"[Title/Abstract] OR "ovarian cancer"[Title/Abstract] OR "infertility"[Title/Abstract] OR "recurrent implantation failure" OR "RIF" [Title/Abstract] OR "miscarriage"[Title/Abstract] OR “genital”[Title/Abstract] OR "endometritis"[Title/Abstract] OR “adenomyosis”[Title/Abstract] OR “menopause”[Title/Abstract] OR “cervical cancer”[Title/Abstract])

**Outcomes**

("cervicovaginal microbiome"[Title/Abstract] OR "cervicovaginal microbiota"[Title/Abstract] OR "cervicovaginal flora"[Title/Abstract] OR "cervicovaginal microflora"[Title/Abstract] OR "cervicovaginal microorganism*"[Title/Abstract] OR "cervicovaginal bacteria"[Title/Abstract] OR "cervicovaginal microbes"[Title/Abstract] OR "cervicovaginal microbial community"[Title/Abstract] OR "cervicovaginal virome"[Title/Abstract])

#### CERVIX (n = 101)

**Exposure**

("polycystic ovary syndrome"[Title/Abstract] OR "PCOS"[Title/Abstract] OR "endometriosis"[Title/Abstract] OR myoma*[Title/Abstract] OR uterine fibroid*[Title/Abstract] OR "uterine cancer"[Title/Abstract] OR "endometrial cancer"[Title/Abstract] OR "ovarian cancer"[Title/Abstract] OR "infertility"[Title/Abstract] OR "recurrent implantation failure" OR "RIF" [Title/Abstract] OR "miscarriage"[Title/Abstract] OR “genital”[Title/Abstract] OR "endometritis"[Title/Abstract] OR “adenomyosis”[Title/Abstract] OR “menopause”[Title/Abstract] OR “cervical cancer”[Title/Abstract])

**Outcomes**

("cervical microbiome"[Title/Abstract] OR "cervical microbiota"[Title/Abstract] OR "cervical flora"[Title/Abstract] OR "cervical microflora"[Title/Abstract] OR "cervical microorganism*"[Title/Abstract] OR "cervical bacteria"[Title/Abstract] OR "cervical microbes"[Title/Abstract] OR "cervical microbial community"[Title/Abstract] OR "cervical virome"[Title/Abstract])

#### ENDOMETRIUM + UTERUS (n = 284)

**Exposure**

("polycystic ovary syndrome"[Title/Abstract] OR "PCOS"[Title/Abstract] OR "endometriosis"[Title/Abstract] OR myoma*[Title/Abstract] OR uterine fibroid*[Title/Abstract] OR "uterine cancer"[Title/Abstract] OR "endometrial cancer"[Title/Abstract] OR "ovarian cancer"[Title/Abstract] OR "infertility"[Title/Abstract] OR "recurrent implantation failure" OR "RIF" [Title/Abstract] OR "miscarriage"[Title/Abstract] OR “genital”[Title/Abstract] OR "endometritis"[Title/Abstract] OR “adenomyosis”[Title/Abstract] OR “menopause”[Title/Abstract] OR “cervical cancer”[Title/Abstract])

**Outcomes**

("uterine microbiome"[Title/Abstract] OR "uterine microbiota"[Title/Abstract] OR "uterine flora"[Title/Abstract] OR "uterine microflora"[Title/Abstract] OR "uterine microorganism*"[Title/Abstract] OR "uterine bacteria"[Title/Abstract] OR "uterine microbes"[Title/Abstract] OR "uterine microbial community"[Title/Abstract] OR "uterine virome"[Title/Abstract] OR "endometrial microbiome"[Title/Abstract] OR "endometrial microbiota"[Title/Abstract] OR "endometrial flora"[Title/Abstract] OR "endometrial microflora"[Title/Abstract] OR "endometrial microorganism*"[Title/Abstract] OR "endometrial bacteria"[Title/Abstract] OR "endometrial microbes"[Title/Abstract] OR "endometrial microbial community"[Title/Abstract] OR "endometrial virome"[Title/Abstract])

### UPPER REPRODUCTIVE TRACT (n = 127)

#### Exposure

("polycystic ovary syndrome"[Title/Abstract] OR "PCOS"[Title/Abstract] OR "endometriosis"[Title/Abstract] OR myoma*[Title/Abstract] OR "uterine fibroid*"[Title/Abstract] OR "uterine cancer"[Title/Abstract] OR "endometrial cancer"[Title/Abstract] OR "ovarian cancer"[Title/Abstract] OR "infertility"[Title/Abstract] OR "recurrent implantation failure"[Title/Abstract] OR "RIF"[Title/Abstract] OR "miscarriage"[Title/Abstract] OR "genital"[Title/Abstract] OR "endometritis"[Title/Abstract] OR "adenomyosis"[Title/Abstract] OR "menopause"[Title/Abstract] OR "cervical cancer"[Title/Abstract])

#### Outcomes

("ovarian microbiome"[Title/Abstract] OR "ovarian microbiota"[Title/Abstract] OR "ovarian flora"[Title/Abstract] OR "ovarian microflora"[Title/Abstract] OR "ovarian microorganism*"[Title/Abstract] OR "ovarian bacteria"[Title/Abstract] OR "ovarian microbes"[Title/Abstract] OR "ovarian microbial community"[Title/Abstract] OR "ovarian virome"[Title/Abstract] OR "fallopian tube microbiome"[Title/Abstract] OR "fallopian tube microbiota"[Title/Abstract] OR "fallopian tube flora"[Title/Abstract] OR "fallopian tube microflora"[Title/Abstract] OR "fallopian tube microorganism*"[Title/Abstract] OR "fallopian tube bacteria"[Title/Abstract] OR "fallopian tube microbes"[Title/Abstract] OR "fallopian tube microbial community"[Title/Abstract] OR "fallopian tube virome"[Title/Abstract] OR "upper reproductive tract microbiome"[Title/Abstract] OR "upper reproductive tract microbiota"[Title/Abstract] OR "upper reproductive tract flora"[Title/Abstract] OR "upper reproductive tract microflora"[Title/Abstract] OR "upper reproductive tract microorganism*"[Title/Abstract] OR "upper reproductive tract bacteria"[Title/Abstract] OR "upper reproductive tract microbes"[Title/Abstract] OR "upper reproductive tract microbial community"[Title/Abstract] OR "upper reproductive tract virome"[Title/Abstract] OR "female upper reproductive microbiome"[Title/Abstract] OR "endometrial microbiome"[Title/Abstract] OR "microbial profiles"[Title/Abstract] OR "microbial communities"[Title/Abstract])

#### Sequencing

("16S"[Title/Abstract] OR "16S rRNA"[Title/Abstract] OR "16S ribosomal"[Title/Abstract] OR "16S sequencing"[Title/Abstract] OR "16S metagenomic*"[Title/Abstract] OR "shotgun"[Title/Abstract] OR "WGS"[Title/Abstract] OR "whole genome sequencing"[Title/Abstract])

**Table S3.** Curated consensus list of contaminant taxa, compiled from multi-study contamination benchmarks (Eisenhofer *et al.*, 2019; Salter *et al.*, 2014)

| List of contaminant taxa | | | |
| --- | --- | --- | --- |
| *Achromobacter* | *Cloacibacterium* | *Limnohabitans* | *Ralstonia* |
| *Acidovorax* | *Comamonas* | *Massilia* | *Rhizobium* |
| *Acinetobacter* | *Corynebacterium* | *Mesorhizobium* | *Rhodococcus* |
| *Afipia* | *Cupriavidus* | *Methylobacterium* | *Roseomonas* |
| *Alcaligenes* | *Cutibacterium* | *Microbacterium* | *Sphingobium* |
| *Aquabacterium* | *Delftia* | *Micrococcus* | *Sphingomonas* |
| *Arthrobacter* | *Devosia* | *Novosphingobium* | *Sphingopyxis* |
| *Bacillus* | *Enhydrobacter* | *Ochrobactrum* | *Staphylococcus* |
| *Bradyrhizobium* | *Flavobacterium* | *Paenibacillus* | *Stenotrophomonas* |
| *Brevundimonas* | *Herbaspirillum* | *Pelomonas* | *Tepidomonas* |
| *Burkholderia* | *Janthinobacterium* | *Phyllobacterium* | *Xanthomonas* |
| *Caulobacter* | *Kocuria* | *Propionibacterium* | |
| *Chryseobacterium* | *Leifsonia* | *Pseudomonas* | |

**Table S4.** Preferred Reporting Items for Systematic Reviews and Meta-Analyses extension for Living Systematic Reviews (PRISMA-LSR) checklist.

| **Section and topic** | **PRISMA 2020 checklist items*** | **PRISMA-LSR checklist** | | **Reported on page #** |
| --- | --- | --- | --- | --- |
| | | **Items** | **Elements** | |
| **Title** | | | | |
| Title | 1. Identify the report as a systematic review | — | • Identify the report as “living” in the title† | 3, 7 ("living" in the PROSPERO title, not in the manuscript title) |
| | | | • Provide the version number | 3, 12 |
| **Abstract** | | | | |
| Abstract | 2. See PRISMA 2020 for abstracts checklist | — | • Indicate whether the LSR is being retired from the living mode after the publication of the current version, if applicable | NA |
| **Introduction** | | | | |
| Rationale | 3. Describe the rationale for the review in the context of existing knowledge | — | • Justify the use of the living mode | 6, 12, 24 |
| | | — | • Cite the preceding version of the LSR, if applicable | NA (first version) |
| Objectives | 4. Provide an explicit statement of the objective(s) or question(s) the review addresses | — | • Describe and justify any changes since the preceding version to the review's objective(s) or question(s) | 6; NA (first version) |
| **Methods** | | | | |
| Living mode parameters | — | L1. Specify the living mode parameters | • Specify the planned schedule of the search for each source (eg, at a prespecified interval, following predefined triggers) | 12, 24 |
| | | | • Specify the planned schedules for the remaining steps of the systematic review (eg, at a prespecified interval, following predefined triggers), if applicable. The remaining steps include screening, data collection, risk of bias assessment, analysis, certainty of evidence | 12 |

| **Section and topic** | **PRISMA 2020 checklist items*** | **PRISMA-LSR checklist** | | **Reported on page #** |
| --- | --- | --- | --- | --- |
| | | **Items** | **Elements** | |
| | | | assessment, publication | |
| | | | • Specify the plan for retirement from the living mode (eg, based on a prespecified timeline, following predefined triggers), if there is one. If there is no such plan, indicate so | Not reported |
| Eligibility criteria | 5. Specify the inclusion and exclusion criteria for the review and how studies were grouped for the syntheses | — | — | 7–8; Table S1 |
| Information sources | 6. Specify all databases, registers, websites, organisations, reference lists, and other sources searched or consulted to identify studies. Specify the date when each source was last searched or consulted | — | — | 7 |
| Search strategy | 7. Present the full search strategies for all databases, registers and websites, including any filters and limits used | — | — | 7; Table S2 |
| Selection process | 8. Specify the methods used to decide whether a study met the inclusion criteria of the review, including how many reviewers screened each record and each report retrieved, whether they worked independently, and if applicable, details of automation tools used in the process | — | — | 7 |
| Data collection process | 9. Specify the methods used to collect data from reports, including how many reviewers collected data from each report, whether they worked independently, any processes for obtaining or confirming data from study investigators, and if | — | • Describe whether the review team updated or planned to update collected data for a previously included study when relevant | 7–8, 25 |

| **Section and topic** | **PRISMA 2020 checklist items*** | **PRISMA-LSR checklist** | | **Reported on page #** |
| --- | --- | --- | --- | --- |
| | | **Items** | **Elements** | |
| | applicable, details of automation tools used in the process | | | |
| Data items | 10a. List and define all outcomes for which data were sought. Specify whether all results that were compatible with each outcome domain in each study were sought (eg, for all measures, time points, analyses), and if not, the methods used to decide which results to collect | — | — | 8–11 |
| | 10b. List and define all other variables for which data were sought (eg, participant and intervention characteristics, funding sources). Describe any assumptions made about any missing or unclear information | — | — | 8 |
| Study risk of bias assessment | 11. Specify the methods used to assess risk of bias in the included studies, including details of the tool(s) used, how many reviewers assessed each study and whether they worked independently, and if applicable, details of automation tools used in the process | — | • Describe whether the review team updated or planned to update risk of bias information for a previously included study when relevant | Not assessed (not feasible given the number of included studies); not planned for future versions |
| Effect measures | 12. Specify for each outcome the effect measure(s) (eg, risk ratio, mean difference) used in the synthesis or presentation of results | — | — | 12–14 |
| Synthesis methods | 13a. Describe the processes used to decide which studies were eligible for each synthesis (eg, tabulating the study intervention characteristics and comparing against the planned groups for each synthesis—item 5) | — | — | 7–8, 10, 12–13 |

| **Section and topic** | **PRISMA 2020 checklist items*** | **PRISMA-LSR checklist** | | **Reported on page #** |
| --- | --- | --- | --- | --- |
| | | **Items** | **Elements** | |
| | 13b. Describe any methods required to prepare the data for presentation or synthesis, such as handling of missing summary statistics, or data conversions | — | — | 8–11 |
| | 13c. Describe any methods used to tabulate or visually display results of individual studies and syntheses | — | — | 13–14 |
| | 13d. Describe any methods used to synthesise results and provide a rationale for the choice(s). If meta-analysis was performed, describe the model(s), method(s) to identify the presence and extent of statistical heterogeneity, and software package(s) used | — | • Report any analytical methods applied specifically because of the living mode | 12–14 (pooled re-analysis of individual-sample raw data, study as covariate); no living-specific methods |
| | 13e. Describe any methods used to explore possible causes of heterogeneity among study results (eg, subgroup analysis, meta-regression) | — | — | 10, 13–14 |
| | 13f. Describe any sensitivity analyses conducted to assess robustness of the synthesised results | — | — | 14–15 |
| Reporting bias assessment | 14. Describe any methods used to assess risk of bias due to missing results in a synthesis (arising from reporting biases) | — | — | NA (not assessed) |
| Certainty assessment | 15. Describe any methods used to assess certainty (or confidence) in the body of evidence for an outcome | — | — | NA (not assessed) |
| Changes to the methods | — | L2. Describe changes to the methods | • Describe and justify any changes since the preceding version to the methods (items L1, 5-15) | NA (first version) |
| | | | • If there are no changes to the methods, | NA (first version) |

| **Section and topic** | **PRISMA 2020 checklist items*** | **PRISMA-LSR checklist** | | **Reported on page #** |
| --- | --- | --- | --- | --- |
| | | **Items** | **Elements** | |
| | | | indicate so | |
| | | | • Indicate whether the changes to the methods were applied to previously included studies | NA (first version) |
| **Results** | | | | |
| Study selection | 16a. Describe the results of the search and selection process, from the number of records identified in the search to the number of studies included in the review, ideally using a flow diagram | — | • Describe what triggered the current version, if applicable | NA (first version) |
| | | | • Ideally, use a flow diagram to illustrate the results of the search and selection processes in the different versions of the review using one of the LSR tailored flow diagrams | 15–16; Fig. 1 |
| | 16b. Cite studies that might appear to meet the inclusion criteria, but which were excluded, and explain why they were excluded | — | — | 16; Fig. 1 |
| Study characteristics | 17. Cite each included study and present its characteristics | — | — | 17; Table S5 |
| Risk of bias in studies | 18. Present assessments of risk of bias for each included study | — | — | Not assessed (not feasible given the number of included studies) |
| Results of individual studies | 19. For all outcomes, present, for each study: (a) summary statistics for each group (if appropriate) and (b) an effect estimate and its precision (eg, confidence or credible interval), ideally using structured tables or plots | — | — | 20, Fig. 6 (per-study results in the Search module) |
| Results of syntheses | 20a. For each synthesis, briefly summarise the characteristics and risk of bias among contributing studies | — | — | 16–17; Table S5 |

| **Section and topic** | **PRISMA 2020 checklist items*** | **PRISMA-LSR checklist** | | **Reported on page #** |
|---|---|---|---|---|
| | | **Items** | **Elements** | |
| | 20b. Present results of all statistical syntheses conducted. If meta-analysis was done, present for each the summary estimate and its precision (eg, confidence or credible interval) and measures of statistical heterogeneity. If comparing groups, describe the direction of the effect | — | • Report results of any analytical methods applied specifically because of the living mode | 17–20; Figs. 3–6 |
| | 20c. Present results of all investigations of possible causes of heterogeneity among study results | — | — | NA |
| | 20d. Present results of all sensitivity analyses conducted to assess the robustness of the synthesised results | — | — | NA |
| Reporting biases | 21. Present assessments of risk of bias due to missing results (arising from reporting biases) for each synthesis assessed | — | — | NA (not assessed) |
| Certainty of evidence | 22. Present assessments of certainty (or confidence) in the body of evidence for each outcome assessed | — | — | NA (not assessed) |
| Changes to the results | — | L3. Describe changes to the results | • Indicate the studies that were included since the preceding version (related to PRISMA 2020 item 17) | NA (first version) |
| | | | •Describe and justify the changes since the preceding version in the eligibility status of any study (ie, excluding a previously included study, including a previously excluded study; related to PRISMA 2020 item 16) | NA (first version) |
| | | | • Describe any other consequential changes since the preceding version to the results | NA (first version) |

| **Section and topic** | **PRISMA 2020 checklist items*** | **PRISMA-LSR checklist** | | **Reported on page #** |
| --- | --- | --- | --- | --- |
| | | **Items** | **Elements** | |
| | | | • If there are no changes to the results, indicate so | NA (first version) |
| **Discussion** | | | | |
| Discussion | 23a. Provide a general interpretation of the results in the context of other evidence | — | — | 20–22 |
| | 23b. Discuss any limitations of the evidence included in the review | — | — | 22–24 |
| | 23c. Discuss any limitations of the review processes used | — | • Discuss any limitations related to the living mode | 24; living-mode limitations not discussed |
| | 23d. Discuss implications of the results for practice, policy, and future research | — | • Describe any changes since the preceding version to the implications of the results for practice, policy, and future research | NA (first version) |
| | | | • Describe and justify any planned changes to review methods in upcoming review versions | 24–25 |
| | | | • Indicate and justify whether the LSR is being retired from the living mode following the publication of the current version, if applicable | NA |
| **Other information** | | | | |
| Registration and protocol | 24a. Provide registration information for the review, including register name and registration number, or state that the review was not registered | — | — | 7 (PROSPERO CRD420261443155) |
| | 24b. Indicate where the review protocol can be accessed, or state that a protocol was not prepared | — | — | 7 (PROSPERO record) |
| | 24c. Describe and explain any amendments to information provided at registration or in the protocol‡ | — | — | NA (see L2) |

| **Section and topic** | **PRISMA 2020 checklist items*** | **PRISMA-LSR checklist** | | **Reported on page #** |
|---|---|---|---|---|
| | | **Items** | **Elements** | |
| Support | 25. Describe sources of financial or non-financial support for the review, and the role of the funders or sponsors in the review | — | • Describe the sources of financial or non-financial support and the roles of funders or sponsors in each of the versions of the LSR | 28–29 |
| Competing interests | 26. Declare any competing interests of review authors | — | • Describe the competing interests of review authors and how they were managed for each of the versions of the LSR | 28 |
| Availability of data, code and other materials | 27. Report which of the following are publicly available and where they can be found: template data collection forms; data extracted from included studies; data used for all analyses; analytic code; any other materials used in the review | | • Describe any changes since the preceding version to the accessibility of data, code and materials | 28; Tables S2, S5 |
| Authors and their roles for each version of the LSR | — | L4. Provide the list of authors and their roles for each version of the LSR | — | 29 |

*Elements of the PRISMA 2020 checklist are not listed here. However, they should also be reported if applicable.

†While PRISMA 2020 item 1 included an additional (ie, non-essential) element to report whether “the review is a continually updated (‘living’) systematic review,” in PRISMA-LSR, this is an essential element.

‡Item 24c of the PRISMA 2020 checklist is replaced by item L2 of the PRISMA-LSR checklist.
