## Extended methods for "ReproMB Atlas: a web-based tool for mining the female reproductive tract and the gut microbiomes"

### Additional file 3

#### Supplementary Data. Extended methods: technical implementation of the web platform

The web platform is available at https://repromb.ugr.es. All software mentioned below are listed in Supplementary Table SM1.

##### Architecture

The platform has three components: a PostgreSQL database [1] with the atlas tables, an analysis server written in Python [2], and a single-page web application. The browser sends each request with the selected site, conditions, groups and filters to the server’s JSON interface (REST API), and the server returns the computed result, which the client draws as figures and tables. No calculation is done in the browser. The server keeps no user accounts or sessions.

Requests reach the server over HTTPS through Caddy [3], which terminates TLS and passes them to nginx [4]. nginx serves the compiled client and forwards to the analysis server only the endpoints listed in Supplementary Table SM2. The database sits on an internal network that cannot be reached from outside the host.

##### Data layer

Each anatomical site is a PostgreSQL table with one row per sample: the harmonised metadata are text columns, and every taxon has a numeric column of relative abundance named by a stable code. A dictionary table maps these codes to taxonomic names, lineages and external identifiers. Since all analyses work on whole sample-by-taxon matrices and the tables do not change between releases, a site is read with a single query. The tables are written by Python loading scripts, based on pandas [5, 6] and psycopg2 [7], that run in their own container with an administrative account, whereas the analysis server connects with a read-only account.

#### Analysis server

The server uses FastAPI [8] on Python 3.11, runs on Uvicorn [9] and reads the database through SQLAlchemy [10]. Calculations rely on pandas [5, 6], NumPy [11], SciPy [12], scikit-bio [13], scikit-posthocs [14] and umap-learn [15], which uses Numba [16] for just-in-time compilation. GET is used for endpoints that only take parameters. Endpoints that receive a user-defined grouping, sent as a JSON mapping from clinical condition to group, use POST. Metadata filters travel as a JSON-encoded query parameter; unknown fields or malformed values are discarded rather than raising an error. The site name is checked against the list of site tables before the database is queried. Unhandled errors return a generic message to the client and are written to the log, and the interactive API documentation is switched off in production.

The server runs as a single process, so all requests share its memory. Each site table is loaded once per release and kept in memory. Distance matrices, ordinations and permutation tests, the slowest calculations, are stored in a least-recently-used cache of 64 entries keyed by site, grouping and filters, and the unfiltered ordinations of every site are computed by a background thread at start-up. Per-taxon statistics are summarised on the server, and only the summary is sent to the client.

#### Web client

The client is written in TypeScript [17] with Vue 3 single-file components [18] and built with Vite [19] into static files with content-hashed names. Each view has its own URL through Vue Router [20], for example `/data/vagina` or `/Analytic/uterus`. API calls are made with axios [21], the layout uses Bootstrap 5 [22], and the figures are drawn on HTML canvas with Chart.js 3 [23] and its box-plot extension [24], which provides the violin plots. On the home page, the anatomical map is an inline SVG that reacts to hover and click; a world map gives the number of samples per country of origin. Any chart can be shown as a table. Tables are exported to CSV in the browser, encoded as UTF-8 with a byte-order mark so that spreadsheet programs read accented characters. Optional guided tours explain the data and analytics views. The API address is fixed at build time.

#### Deployment

The platform runs on the repromb.ugr.es server of the University of Granada in Docker containers [25] managed with Docker Compose (Supplementary Table SM3) [26], all with fixed image versions. The analysis server image is based on the slim Python 3.11 image, installs dependencies from a fully pinned lock file and runs as an unprivileged user. The client is compiled in a Node.js build stage [27] and served by an unprivileged nginx image. The database uses the official PostgreSQL image with a named volume. Caddy serves the TLS certificate issued for repromb.ugr.es by the University of Granada through the GÉANT Trusted Certificate Service (HARICA), redirects HTTP to HTTPS and sends the HTTP Strict Transport Security header.. Only ports 80 and 443 are open to the outside; the host also runs a firewall and an intrusion-prevention service that protects remote administration.

Cross-origin requests are accepted only from University of Granada domains and request bodies are limited to 64 KB. nginx rate-limits the computational endpoints to 30 requests per second per client, with bursts of up to 300, and answers HTTP 429 above that. Every response carries standard security headers that disable MIME sniffing, framing by other sites, full referrer disclosure and access to camera, microphone and location. Text responses are compressed with gzip. Browsers cache the versioned files of the interface, and the entry page is revalidated on every visit.

#### Operation and quality assurance

All containers have health checks, and a scheduled job queries the public health endpoint every five minutes. The database is backed up after each release and regularly (`pg_dump`, custom format); a backup is kept only after its contents have been listed successfully. The restore procedure is documented and has been tested by a full restoration, which gave identical row counts. Automated tests are run with pytest [28], and dependencies are audited with pip-audit [29] and npm audit [30].

To publish a new data release, the database is backed up, the loading scripts are run, the release receives an identifier of the form year.month (currently 2026.11) and the analysis server is restarted to rebuild its caches. The identifier is shown on the website and returned by the `/version` endpoint. Container images are tagged with the release, and redeploying an earlier tag restores the previous version. The code of the processing pipeline is publicly available under the MIT licence at https://github.com/ReproMB/Atlas-Pipeline, and the curated atlas tables have been deposited in Zenodo [31] under a CC BY 4.0 licence (https://doi.org/10.5281/zenodo.24304192).

### Supplementary tables

**Supplementary Table SM1.** Software used in the web platform.

| Layer | Software | Version | Role |
| --- | --- | --- | --- |
| Database | PostgreSQL | 16.15 | Atlas tables |
| Analysis server | Python | 3.11 | Language |
| Analysis server | FastAPI / Uvicorn | 0.161.1 / 0.54.0 | Web API and ASGI server |
| Analysis server | SQLAlchemy / psycopg2 | 2.0.55 / 2.9.13 | Database access |
| Analysis server | pandas / NumPy | 2.3.3 / 2.3.5 | Data handling, numerical computing |
| Analysis server | SciPy | 1.17.1 | Statistical tests, distances |
| Analysis server | scikit-bio | 0.7.4 | Diversity, PCoA, PERMANOVA |
| Analysis server | scikit-posthocs | 0.14.0 | Post hoc tests |
| Analysis server | umap-learn / Numba | 0.5.12 / 0.68.0 | UMAP |
| Web client | TypeScript | 5.8.3 | Language |
| Web client | Vue.js / Vue Router | 3.5.44 / 4.5.0 | Interface framework, routing |
| Web client | Vite | 4.5.13 | Build tool |
| Web client | axios | 1.20.0 | HTTP client |
| Web client | Bootstrap | 5.3.5 | Responsive layout |
| Web client | Chart.js / chartjs-chart-boxplot | 3.9.1 / 3.10.0 | Figures, violin plots |
| Deployment | Docker Engine / Docker Compose | 28.1.1 / 2.35.1 | Containers and orchestration |
| Deployment | Node.js | 22.23.4 | Client build stage |
| Deployment | nginx | 1.30.6 | Static files, reverse proxy |
| Deployment | Caddy | 2.10.2 | HTTPS (TLS Termination) |
| Quality | pytest | 8.4.2 | Automated tests |
| Quality | pip-audit / npm audit | 2.10.1 / 10.9.9 | Dependency audits |

**Supplementary Table SM2.** Public API endpoints (all read-only, JSON). *site* means vagina, cervix, cervicovaginal, endometrium, rectum or gut.

| Endpoint | Method | Returns |
| --- | --- | --- |
| /summary, /counts | GET | Atlas-wide counters; samples per site |
| /version, /health | GET | Dataset release; service and database status |
| /data/mother | GET | Taxon dictionary |
| /site_metadata, /site_conditions, /cohort_summary | GET | Filter options; conditions with sample counts; cohort description |
| /data_table, /lactobacillus_species | GET | Per-taxon statistics; *Lactobacillus* composition |
| /abundancias, /abundancia_por_grupo | GET / POST | Mean relative abundance per condition / per group |

| Endpoint | Method | Returns |
| --- | --- | --- |
| /shannon, /richness | GET / POST | Per-sample alpha diversity |
| /shannon_pvalue, /richness_pvalue, /shannon_posthoc, /richness_posthoc | POST | Group tests and post hoc comparisons |
| /beta, /beta_por_grupo, /umap | GET / POST | Ordinations and PERMANOVA; UMAP coordinates |
| /biomarcadores | POST | Per-taxon tests between groups with $q$-values |
| /search_abundancia | GET | Taxon search by condition and by study |

**Supplementary Table SM3.** Containers of the production deployment.

| Service | Image | Network exposure | Function |
| --- | --- | --- | --- |
| caddy | caddy:2.10.2-alpine | Public, ports 80 and 443 | TLS termination, HTTPS redirect, HSTS |
| nginx | repromb-web (nginx 1.30, Alpine) | Reverse proxy only | Web client; endpoint allow-list; rate limiting |
| fastapi | repromb-api (python:3.11-slim) | Internal network | Analysis server (read-only database account) |
| db | postgres:16.15 | Internal network | Atlas tables (named volume, regular backups) |
| etl (on demand) | repromb-api | Internal network | Loading scripts (administrative account) |

#### Supplementary references


1. PostgreSQL Global Development Group. PostgreSQL (version 16.15). 2026. https://www.postgresql.org. Accessed 28 Oct 2026.

2. Python Software Foundation. Python (version 3.11). 2022. https://www.python.org. Accessed 30 Oct 2026.

3. Holt M, The Caddy Contributors. Caddy (version 2.10.2). 2025. https://caddyserver.com. Accessed 28 Oct 2026.

4. F5, Inc. nginx (version 1.30.6). 2026. https://nginx.org. Accessed 28 Oct 2026.

5. McKinney W. Data structures for statistical computing in Python. In: van der Walt S, Millman J, editors. Proceedings of the 9th Python in Science Conference. 2010. p. 56-61.

6. The pandas development team. pandas-dev/pandas: Pandas (version 2.3.3). Zenodo. 2025. https://doi.org/10.5281/zenodo.3509134.

7. Di Gregorio F, Varrazzo D. psycopg2 (version 2.9.13). 2026. https://www.psycopg.org. Accessed 28 Oct 2026.

8. Ramírez S. FastAPI (version 0.161.1). 2026. https://fastapi.tiangolo.com. Accessed 28 Oct 2026.

9. Trylesinski M, Christie T. Uvicorn (version 0.54.0). 2026. https://uvicorn.dev. Accessed 28 Oct 2026.

10. Bayer M. SQLAlchemy. In: Brown A, Wilson G, editors. The architecture of open source applications, vol. 2. 2012. https://aosabook.org/en/v2/sqlalchemy.html. Accessed 28 Oct 2026.

11. Harris CR, Millman KJ, van der Walt SJ, Gommers R, Virtanen P, Cournapeau D, et al. Array programming with NumPy. Nature. 2020;585:357-62.

12. Virtanen P, Gommers R, Oliphant TE, Haberland M, Reddy T, Cournapeau D, et al. SciPy 1.0: fundamental algorithms for scientific computing in Python. Nat Methods. 2020;17:261-72.

13. Aton M, McDonald D, Alastuey JC, Azom R, Batra P, Bezshapkin V, et al. Scikit-bio: a fundamental Python library for biological omic data analysis. Nat Methods. 2026;23:274-6.

14. Terpilowski M. scikit-posthocs: pairwise multiple comparison tests in Python. J Open Source Softw. 2019;4:1169.

15. McInnes L, Healy J, Saul N, Großberger L. UMAP: Uniform Manifold Approximation and Projection. J Open Source Softw. 2018;3:861.

16. Lam SK, Pitrou A, Seibert S. Numba: a LLVM-based Python JIT compiler. In: Proceedings of the Second Workshop on the LLVM Compiler Infrastructure in HPC (LLVM '15). New York: ACM; 2015. p. 1-6.

17. Microsoft Corporation. TypeScript (version 5.8.3). 2025. https://www.typescriptlang.org. Accessed 30 Oct 2026.

18. You E. Vue.js (version 3.5.44). 2026. https://vuejs.org. Accessed 28 Oct 2026.

19. You E. Vite (version 4.5.13). 2025. https://vite.dev. Accessed 28 Oct 2026.

20. San Martín Morote E. Vue Router (version 4.5.0). 2024. https://router.vuejs.org. Accessed 28 Oct 2026.

21. Zabriskie M. axios (version 1.20.0). 2026. https://axios-http.com. Accessed 30 Oct 2026.

22. The Bootstrap Authors. Bootstrap (version 5.3.5). 2025. https://getbootstrap.com. Accessed 30 Oct 2026.

23. Chart.js Contributors. Chart.js (version 3.9.1). 2022. https://www.chartjs.org. Accessed 30 Oct 2026.

24. Gratzl S. chartjs-chart-boxplot (version 3.10.0). 2022. https://github.com/sgratzl/chartjs-chart-boxplot. Accessed 30 Oct 2026.

25. Docker, Inc. Docker Engine (version 28.1.1). 2025. https://www.docker.com. Accessed 30 Oct 2026.

26. Docker, Inc. Docker Compose (version 2.35.1). 2025. https://docs.docker.com/compose/. Accessed 30 Oct 2026.

27. OpenJS Foundation. Node.js (version 22.23.4). 2026. https://nodejs.org. Accessed 30 Oct 2026.

28. Krekel H, Oliveira B, Pfannschmidt R, Bruynooghe F, Laugher B, Bruhin F. pytest (version 8.4.2). 2025. https://pytest.org. Accessed 30 Oct 2026.

29. Python Packaging Authority. pip-audit (version 2.10.1). 2026. https://github.com/pypa/pip-audit. Accessed 30 Oct 2026.

30. npm, Inc. npm (version 10.9.9). 2026. https://docs.npmjs.com/cli. Accessed 30 Oct 2026.

31. Garach I, Leonés-Baños I, Folch BA, Jalón B, Abad V, Zhou S, et al. ReproMB Atlas: curated atlas tables, release 2026.11. Zenodo. 2026. https://doi.org/10.5281/zenodo.24304192
