## Supplementary material for "ReproMB Atlas: a web-based tool for mining the female reproductive tract and the gut microbiomes": Studies included

### Additional file 4

**Table S5. Studies included in the ReproMB Atlas.** Number of samples contributed to each anatomical site is highlighted.

| Study | Title | Journal | DOI | Accession | Vagina | Endometrium | Cervix | Gut | Rectum | Cervicovaginal | Total |
|---|---|---|---|---|---|---|---|---|---|---|---|
| Bassis *et al.*, 2023 [1] | Vaginal microbiota of adolescents and their mothers: A preliminary study of vertical transmission and persistence | Front Microbiomes | 10.3389/frmbi.2023.1129394 | PRJNA547595 | 106 | – | – | – | – | – | **106** |
| Baud *et al.*, 2025 [2] | Genital microbiota in infertile couples | Reprod Biomed Online | 10.1016/j.rbmo.2025.105056 | PRJNA942221 | 65 | – | – | – | – | – | **65** |
| Bokulich *et al.*, 2022 [3] | Multi-omics data integration reveals metabolome as the top predictor of the cervicovaginal microenvironment | PLoS Comput Biol | 10.1371/journal.pcbi.1009876 | PRJNA518153 | 77 | – | – | – | – | – | **77** |
| Bui *et al.*, 2023 [4] | The endometrial microbiota of women with or without a live birth within 12 months after a first failed IVF/ICSI cycle | Sci Rep | 10.1038/s41598-023-30591-2 | PRJEB53740 | – | 120 | – | – | – | – | **120** |
| Ceccarani *et al.*, 2019 [5] | Diversity of vaginal microbiome and metabolome during genital infections | Sci Rep | 10.1038/s41598-019-50410-x | PRJNA523312 | 21 | – | – | – | – | – | **21** |
| Chao *et al.*, 2022 [6] | Analysis of endometrial lavage microbiota reveals an increased relative abundance of the plastic-degrading bacteria *Bacillus pseudofirmus* and *Stenotrophomonas rhizophila* in women with endometrial cancer/endometrial hyperplasia | Front Cell Infect Microbiol | 10.3389/fcimb.2022.1031967 | PRJNA843535 | – | 35 | – | – | – | – | **35** |
| Chávez-Torres *et al.*, 2023 [7] | The vaginal microbiota of women living with HIV on suppressive antiretroviral therapy and its relation to high-risk human papillomavirus infection | BMC Microbiol | 10.1186/s12866-023-02769-1 | PRJNA814210 | 37 | – | – | – | – | – | **37** |
| Chen *et al.*, 2017 [8] | The microbiota continuum along the female reproductive tract and its relation to uterine-related diseases | Nat Commun | 10.1038/s41467-017-00901-0 | PRJEB16013 | 93 | 36 | 43 | – | – | – | **172** |
| Chen *et al.*, 2020 [9] | Human papillomavirus infection and cervical intraepithelial neoplasia progression are associated with increased vaginal microbiome diversity in a Chinese cohort | BMC Infect Dis | 10.1186/s12879-020-05324-9 | PRJNA415526 | 229 | – | – | – | – | – | **229** |
| Chen *et al.*, 2021 [10] | Reduced stress-associated FKBP5 DNA methylation together with gut microbiota dysbiosis is linked with the progression of obese PCOS patients | NPJ Biofilms Microbiomes | 10.1038/s41522-021-00231-6 | PRJNA737206 | – | – | – | 136 | – | – | **136** |
| Cheng *et al.*, 2024 [11] | Exploring the Clinical Signatures of Cervical Dysplasia Patients and Their Association With Vaginal Microbiota | Cancer Med | 10.1002/cam4.70440 | PRJNA993994 | 254 | – | – | – | – | – | **254** |

| Study | Title | Journal | DOI | Accession | Vagina | Endometrium | Cervix | Gut | Rectum | Cervicovaginal | Total |
|---|---|---|---|---|---|---|---|---|---|---|---|
| Cheong *et al.*, 2019 [12] | Diversity of endocervical microbiota associated with genital *Chlamydia trachomatis* infection and infertility among women visiting obstetrics and gynecology clinics in Malaysia | PLoS One | 10.1371/journal.pone.0224658 | PRJNA566293 | – | – | 35 | – | – | – | **35** |
| Dabee *et al.*, 2019 [13] | Defining characteristics of genital health in South African adolescent girls and young women at high risk for HIV infection | PLoS One | 10.1371/journal.pone.0213975 | PRJEB15497 | 90 | – | – | – | – | – | **90** |
| De Jaeghere *et al.*, 2024 [14] | Associations of the gut microbiome with outcomes in cervical and endometrial cancer patients treated with pembrolizumab: Insights from the phase II PRIMMO trial | Gynecol Oncol | 10.1016/j.ygyno.2024.10.020 | PRJNA1103127 | – | – | – | 33 | – | – | **33** |
| Edfeldt *et al.*, 2023 [15] | Distinct cervical tissue-adherent and luminal microbiome communities correlate with mucosal host gene expression and protein levels in Kenyan sex workers | Microbiome | 10.1186/s40168-023-01502-4 | PRJEB50325 | 42 | – | 36 | – | – | – | **78** |
| Fan *et al.*, 2021 [16] | *Lactobacillus* spp. create a protective micro-ecological environment through regulating the core fucosylation of vaginal epithelial cells against cervical cancer | Cell Death Dis | 10.1038/s41419-021-04388-y | PRJNA725946 | 103 | – | – | – | – | – | **103** |
| Filardo *et al.*, 2024 [17] | A Multi-Strain Oral Probiotic Improves the Balance of the Vaginal Microbiota in Women with Asymptomatic Bacterial Vaginosis: Preliminary Evidence | Nutrients | 10.3390/nu16203469 | PRJNA1137153 | 50 | – | – | – | – | – | **50** |
| Gimeno *et al.*, 2026 [18] | Diet-microbiota interactions influence pregnancy success in females undergoing artificial insemination: insights from the vaginal microbiota and Mediterranean diet | Food Funct | 10.1039/d5fo04208a | PRJNA1234600 | 104 | – | – | – | – | – | **104** |
| Hernandes *et al.*, 2020 [19] | Microbiome Profile of Deep Endometriosis Patients: Comparison of Vaginal Fluid, Endometrium and Lesion | Diagnostics (Basel) | 10.3390/diagnostics10030163 | PRJNA546137 | 21 | 26 | – | – | – | – | **47** |
| Hong *et al.*, 2021 [20] | Clinical Manifestations of Polycystic Ovary Syndrome and Associations With the Vaginal Microbiome: A Cross-Sectional Based Exploratory Study | Front Endocrinol (Lausanne) | 10.3389/fendo.2021.662725 | PRJNA699990 | 89 | – | – | – | – | – | **89** |

| Study | Title | Journal | DOI | Accession | Vagina | Endometrium | Cervix | Gut | Rectum | Cervicovaginal | Total |
|---|---|---|---|---|---:|---:|---:|---:|---:|---:|---:|
| Hu *et al.*, 2022 [21] | Research of cervical microbiota alterations with human papillomavirus infection status and women age in Sanmenxia area of China | Front Microbiol | 10.3389/fmicb.2022.1004664 | PRJNA795603 | – | – | 276 | – | – | – | **276** |
| Hu *et al.*, 2023 [22] | Gut microbiota dysbiosis promotes the development of epithelial ovarian cancer via regulating Hedgehog signaling pathway | Gut Microbes | 10.1080/19490976.2023.2221093 | PRJNA900393 | – | – | – | 60 | – | – | **60** |
| Huang *et al.*, 2021 [23] | Gut Microbiota Exceeds Cervical Microbiota for Early Diagnosis of Endometriosis | Front Cell Infect Microbiol | 10.3389/fcimb.2021.788836 | PRJNA753920 | – | – | 40 | 41 | – | – | **81** |
| Human Microbiome Project Consortium, 2012 [24] | Structure, function and diversity of the healthy human microbiome | Nature | 10.1038/nature11234 | PRJNA48333 | 188 | – | – | 87 | – | – | **275** |
| Jeong *et al.*, 2025 [25] | Cervicovaginal microbial features predict *Chlamydia trachomatis* spread to the upper genital tract of infected women | Infect Immun | 10.1128/iai.00057-25 | PRJNA1136868 | – | – | 70 | – | – | – | **70** |
| Jiang *et al.*, 2021 [26] | Influence of Pelvic Intensity-Modulated Radiation Therapy With Concurrent Cisplatin-Based Chemotherapy of Cervical Cancer on the Vaginal Microbiome | Front Oncol | 10.3389/fonc.2021.615439 | PRJNA687644 | 25 | – | – | – | – | – | **25** |
| Jimenez *et al.*, 2024 [27] | Vaginal and rectal microbiome contribute to genital inflammation in chronic pelvic pain | BMC Med | 10.1186/s12916-024-03500-1 | PRJNA1071129 | 73 | – | – | – | 73 | – | **146** |
| Kaakoush *et al.*, 2022 [28] | Differences in the Active Endometrial Microbiota across Body Weight and Cancer in Humans and Mice | Cancers (Basel) | 10.3390/cancers14092141 | PRJEB50483 | – | 105 | – | – | – | – | **105** |
| Kim *et al.*, 2022 [29] | Clinical Significance of Composition and Functional Diversity of the Vaginal Microbiome in Recurrent Vaginitis | Front Microbiol | 10.3389/fmicb.2022.851670 | PRJEB50183 | 40 | – | – | – | – | – | **40** |
| Lebeer *et al.*, 2023 [30] | A citizen-science-enabled catalogue of the vaginal microbiome and associated factors | Nat Microbiol | 10.1038/s41564-023-01500-0 | PRJEB50407 | 3,416 | – | – | – | – | – | **3,416** |
| Lee *et al.*, 2025 [31] | The reproductive tract microbiome in women with polycystic ovary syndrome and across different menstrual cycle phases | Hum Reprod | 10.1093/humrep/deae270 | PRJNA1079033 | 83 | 80 | – | – | – | – | **163** |

| Study | Title | Journal | DOI | Accession | Vagina | Endometrium | Cervix | Gut | Rectum | Cervicovaginal | Total |
|---|---|---|---|---|---|---|---|---|---|---|---|
| Lee *et al.*, 2026 [32] | Microbiome in women with endometriosis and the in vitro effects of *Lactobacillus reuteri* on human endometrium | Microbiol Spectr | 10.1128/spectrum.03689-25 | PRJNA1431678 | 40 | 31 | – | – | – | – | **71** |
| Li *et al.*, 2018 [33] | The metagenome of the female upper reproductive tract | Gigascience | 10.1093/gigascience/giy107 | PRJEB24147 | – | – | 42 | – | – | – | **42** |
| Li *et al.*, 2021 [34] | Integrated Analysis of Microbiome and Transcriptome Data Reveals the Interplay Between Commensal Bacteria and Fibrin Degradation in Endometrial Cancer | Front Cell Infect Microbiol | 10.3389/fcimb.2021.748558 | PRJNA750303 | – | 40 | – | – | – | – | **40** |
| Li *et al.*, 2023 [35] | Gut Microbiome Dysbiosis in Patients with Endometrial Cancer vs. Healthy Controls Based on 16S rRNA Gene Sequencing | Curr Microbiol | 10.1007/s00284-023-03361-6 | PRJNA897842 | – | – | – | 65 | – | – | **65** |
| Li *et al.*, 2025 [36] | The inconsistent pathogenesis of endometriosis and adenomyosis: insights from endometrial metabolome and microbiome | mSystems | 10.1128/msystems.00202-25 | PRJCA029369 | – | 244 | – | – | – | – | **244** |
| Liang *et al.*, 2021 [37] | Gut microbiota alterations reveal potential gut-brain axis changes in polycystic ovary syndrome | J Endocrinol Invest | 10.1007/s40618-020-01481-5 | PRJNA622999 | – | – | – | 40 | – | – | **40** |
| Liu *et al.*, 2021 [38] | Interactions between gut microbiota and metabolites modulate cytokine network imbalances in women with unexplained miscarriage | NPJ Biofilms Microbiomes | 10.1038/s41522-021-00199-3 | PRJNA700829 | – | – | – | 60 | – | – | **60** |
| Liu *et al.*, 2022 [39] | The relationship between menopausal syndrome and gut microbes | BMC Womens Health | 10.1186/s12905-022-02029-w | PRJNA858179 | – | – | – | 101 | – | – | **101** |
| Łoniewski *et al.*, 2022 [40] | Analysis of correlations between gut microbiota, stool short chain fatty acids, calprotectin and cardiometabolic risk factors in postmenopausal women with obesity: a cross-sectional study | J Transl Med | 10.1186/s12967-022-03801-0 | PRJEB48670 | – | – | – | 114 | – | – | **114** |
| Lu *et al.*, 2021 [41] | Changes in Vaginal Microbiome Diversity in Women With Polycystic Ovary Syndrome | Front Cell Infect Microbiol | 10.3389/fcimb.2021.755741 | PRJNA775858 | 66 | – | – | – | – | – | **66** |
| Lüll *et al.*, 2022 [42] | Differences in microbial profile of endometrial fluid and tissue samples in women with in vitro fertilization failure are driven by *Lactobacillus* abundance | Acta Obstet Gynecol Scand | 10.1111/aogs.14297 | PRJNA771346 | – | 50 | – | – | – | – | **50** |

| Study | Title | Journal | DOI | Accession | Vagina | Endometrium | Cervix | Gut | Rectum | Cervicovaginal | Total |
| --- | --- | --- | --- | --- | ---: | ---: | ---: | ---: | ---: | ---: | ---: |
| Ma *et al.*, 2023 [43] | Vaginal Microbiome Dysbiosis is Associated with the Different Cervical Disease Status | J Microbiol | 10.1007/s12275-023-00039-3 | CNP0002796 | 160 | – | – | – | – | – | **160** |
| Moreno *et al.*, 2016 [44] | Evidence that the endometrial microbiota has an effect on implantation success or failure | Am J Obstet Gynecol | 10.1016/j.ajog.2016.09.075 | PRJNA329174 | 26 | 108 | – | – | – | – | **134** |
| Morikawa *et al.*, 2022 [45] | Altered cervicovaginal microbiota in premenopausal ovarian cancer patients | Gene | 10.1016/j.gene.2021.146083 | PRJNA575808 | – | – | 62 | – | – | – | **62** |
| Nieves-Ramírez *et al.*, 2021 [46] | Cervical Squamous Intraepithelial Lesions Are Associated with Differences in the Vaginal Microbiota of Mexican Women | Microbiol Spectr | 10.1128/Spectrum.00143-21 | PRJNA766648 | 340 | – | – | – | – | – | **340** |
| Park *et al.*, 2026 [47] | Post-coital dynamics of the penile and cervico-vaginal genital microbiome | Microbiome | 10.1186/s40168-026-02364-2 | PRJNA1248021 | – | – | – | – | – | 32 | **32** |
| Parvez *et al.*, 2024 [48] | Understanding the vaginal microbiome among women with different genotypes of human papillomavirus infection in remote Andaman islands | Front Cell Infect Microbiol | 10.3389/fcimb.2024.1486166 | PRJNA1201326 | 44 | – | – | – | – | – | **44** |
| Patel *et al.*, 2022 [49] | Distinct gut and vaginal microbiota profile in women with recurrent implantation failure and unexplained infertility | BMC Womens Health | 10.1186/s12905-022-01681-6 | PRJNA702030 | 24 | – | – | 31 | – | – | **55** |
| Peng *et al.*, 2026 [50] | Impact of gut microbiota on atypical endometrial hyperplasia and endometrial cancer: a comprehensive analysis of microbial composition and metabolomic profiling | BMC Microbiol | 10.1186/s12866-025-04568-2 | PRJCA034591 | – | – | – | 48 | – | – | **48** |
| Perrotta *et al.*, 2020 [51] | The Vaginal Microbiome as a Tool to Predict rASRM Stage of Disease in Endometriosis: a Pilot Study | Reprod Sci | 10.1007/s43032-019-00113-5 | PRJNA424567 | 82 | – | – | – | 79 | – | **161** |
| Peuranpää *et al.*, 2022 [52] | Female reproductive tract microbiota and recurrent pregnancy loss: a nested case-control study | Reprod Biomed Online | 10.1016/j.rbmo.2022.06.008 | PRJEB48310 | 86 | 78 | – | – | – | – | **164** |
| Ravel *et al.*, 2011 [53] | Vaginal microbiome of reproductive-age women | Proc Natl Acad Sci U S A | 10.1073/pnas.1002611107 | SRA022855 | 394 | – | – | – | – | – | **394** |
| Shibata *et al.*, 2021 [54] | Evaluation of DNA extraction protocols from liquid-based cytology specimens for studying cervical microbiota | PLoS One | 10.1371/journal.pone.0237556 | PRJNA598197 | – | – | 80 | – | – | – | **80** |
| Silva *et al.*, 2025 [55] | Microbiota and Postmenopause: The resilience of intestinal bacteria in the face of female hormonal aging | PLoS One | 10.1371/journal.pone.0324712 | PRJNA1223961 | – | – | – | 44 | – | – | **44** |

| Study | Title | Journal | DOI | Accession | Vagina | Endometrium | Cervix | Gut | Rectum | Cervicovaginal | Total |
|---|---|---|---|---|---:|---:|---:|---:|---:|---:|---:|
| Su *et al.*, 2024 [56] | Vaginal and endometrial microbiome dysbiosis associated with adverse embryo transfer outcomes | Reprod Biol Endocrinol | 10.1186/s12958-024-01274-y | PRJNA814891 | 366 | 134 | 153 | – | – | – | **653** |
| Sun *et al.*, 2021 [57] | Comprehensive Characterization of Microbial Community in the Female Genital Tract of Reproductive-Aged Women in China | Front Cell Infect Microbiol | 10.3389/fcimb.2021.649067 | OEP002094 | 170 | 40 | 111 | – | – | – | **321** |
| Talwar *et al.*, 2025 [58] | Identification of distinct stool metabolites in women with endometriosis for non-invasive diagnosis and potential for microbiota-based therapies | Med | 10.1016/j.medj.2024.09.006 | PRJNA1145097 | – | – | – | 50 | – | – | **50** |
| Tortelli *et al.*, 2025 [59] | Characterization of the vaginal microbiome of postmenopausal patients receiving chemoradiation for locally advanced cervical cancer | JCI Insight | 10.1172/jci.insight.176839 | PRJNA1029035 | 25 | – | – | – | – | – | **25** |
| Troha *et al.*, 2026 [60] | Bacterial microbiome analysis of vaginal, cervical, and endometrial samples in patients with adenomyosis during the window of implantation | Microbiol Spectr | 10.1128/spectrum.02791-25 | PRJNA1373171 | 62 | 64 | 64 | – | – | – | **190** |
| Tsementzi *et al.*, 2021 [61] | Changes in the Vaginal Microbiome and Associated Toxicities Following Radiation Therapy for Gynecologic Cancers | Front Cell Infect Microbiol | 10.3389/fcimb.2021.680038 | PRJNA448161 | 71 | – | – | – | – | – | **71** |
| Van Gerwen *et al.*, 2025 [62] | The Impact of Testosterone Therapy on the Vaginal Microbiota of Transgender Men and Nonbinary People: A Prospective Study | J Infect Dis | 10.1093/infdis/jiaf114 | PRJNA1200677 | 72 | – | – | – | – | – | **72** |
| Vicariotto *et al.*, 2024 [63] | Efficacy of *Lactiplantibacillus plantarum* PBS067, *Bifidobacterium animalis* subsp. *lactis* BL050, and *Lacticaseibacillus rhamnosus* LRH020 in the Amelioration of Vaginal Microbiota in Post-Menopausal Women: A Prospective Observational Clinical Trial | Nutrients | 10.3390/nu16030402 | PRJNA1054360 | 43 | – | – | – | – | – | **43** |
| Walsh *et al.*, 2019 [64] | Postmenopause as a key factor in the composition of the Endometrial Cancer Microbiome (ECbiome) | Sci Rep | 10.1038/s41598-019-55720-8 | PRJNA481576 | 293 | 414 | – | 41 | – | – | **748** |
| Walther-António *et al.*, 2016 [65] | Potential contribution of the uterine microbiome in the development of endometrial cancer | Genome Med | 10.1186/s13073-016-0368-y | PRJNA295859 | 19 | 22 | 20 | 9 | – | – | **70** |

| Study | Title | Journal | DOI | Accession | Vagina | Endometrium | Cervix | Gut | Rectum | Cervicovaginal | Total |
|---|---|---|---|---|---:|---:|---:|---:|---:|---:|---:|
| Wang *et al.*, 2021a [66] | Translocation of vaginal microbiota is involved in impairment and protection of uterine health | Nat Commun | 10.1038/s41467-021-24516-8 | PRJNA737052 | 128 | 133 | – | – | – | – | **261** |
| Wang *et al.*, 2021b [67] | The Microbial Composition of Lower Genital Tract May Affect the Outcome of in vitro Fertilization-Embryo Transfer | Front Microbiol | 10.3389/fmicb.2021.729744 | PRJNA741994 | 150 | – | – | – | – | – | **150** |
| Wang *et al.*, 2022a [68] | Endometrial microbiota from endometrial cancer and paired pericancer tissues in postmenopausal women: differences and clinical relevance | Menopause | 10.1097/GME.0000000000002053 | PRJNA847034 | – | 56 | – | – | – | – | **56** |
| Wang *et al.*, 2022b [69] | *Akkermansia* supplementation reverses the tumor-promoting effect of the fecal microbiota transplantation in ovarian cancer | Cell Rep | 10.1016/j.celrep.2022.111890 | PRJNA895557 | – | – | – | 80 | – | – | **80** |
| Wei *et al.*, 2023 [70] | Gut dysbiosis-derived β-glucuronidase promotes the development of endometriosis | Fertil Steril | 10.1016/j.fertnstert.2023.03.032 | PRJNA715328 | – | – | – | 53 | – | – | **53** |
| Wessels *et al.*, 2021 [71] | Endometrial microbiota is more diverse in people with endometriosis than symptomatic controls | Sci Rep | 10.1038/s41598-021-98380-3 | PRJNA722289 | – | 21 | – | – | – | – | **21** |
| Winters *et al.*, 2019 [72] | Does the endometrial cavity have a molecular microbial signature? | Sci Rep | 10.1038/s41598-019-46173-0 | PRJNA543861 | 25 | 22 | 25 | – | 25 | – | **97** |
| Xie *et al.*, 2020 [73] | Revealing the Disturbed Vaginal Micobiota Caused by Cervical Cancer Using High-Throughput Sequencing Technology | Front Cell Infect Microbiol | 10.3389/fcimb.2020.538336 | PRJNA595048 | 61 | – | – | – | – | – | **61** |
| Yaghjyan *et al.*, 2023 [74] | Associations of gut microbiome with endogenous estrogen levels in healthy postmenopausal women | Cancer Causes Control | 10.1007/s10552-023-01728-5 | PRJNA905714 | – | – | – | 164 | – | – | **164** |
| Yan *et al.*, 2025 [75] | Correlation between uterine microbiota and pregnancy outcomes of embryo transfer in overweight and obese women | Front Cell Infect Microbiol | 10.3389/fcimb.2025.1515563 | PRJNA1206777 | – | 45 | – | – | – | – | **45** |
| Yang *et al.*, 2021 [76] | Intestinal Flora is a Key Factor in Insulin Resistance and Contributes to the Development of Polycystic Ovary Syndrome | Endocrinology | 10.1210/endocr/bqab118 | PRJEB38647 | – | – | – | 87 | – | – | **87** |
| Ying *et al.*, 2024 [77] | An altered uterine microbiota with endometrial hyperplasia | BMC Microbiol | 10.1186/s12866-024-03379-1 | PRJNA1004537 | – | 225 | – | – | – | – | **225** |

| Study | Title | Journal | DOI | Accession | Vagina | Endometrium | Cervix | Gut | Rectum | Cervicovaginal | Total |
|---|---|---|---|---|---:|---:|---:|---:|---:|---:|---:|
| Yu *et al.*, 2022 [78] | Gut microbiome in PCOS associates to serum metabolomics: a cross-sectional study | Sci Rep | 10.1038/s41598-022-25041-4 | PRJNA779930 | – | – | – | 40 | – | – | **40** |
| Zhang *et al.*, 2018 [79] | Cervical microbiome is altered in cervical intraepithelial neoplasia after loop electrosurgical excision procedure in china | Sci Rep | 10.1038/s41598-018-23389-0 | PRJNA397378 | – | – | 26 | – | – | – | **26** |
| Zhang *et al.*, 2023 [80] | Alterations in vaginal microbiota in uterine fibroids patients with ultrasound-guided high-intensity focused ultrasound ablation | Front Microbiol | 10.3389/fmicb.2023.1138962 | PRJNA926005 | 77 | – | – | – | – | – | **77** |
| Zhao *et al.*, 2022 [81] | Altered Gut Microbial Profile Accompanied by Abnormal Fatty Acid Metabolism Activity Exacerbates Endometrial Cancer Progression | Microbiol Spectr | 10.1128/spectrum.02612-22 | PRJNA833670 | – | – | – | 36 | – | – | **36** |
| Zhao *et al.*, 2025 [82] | Effects of vaginal microbiota on in vitro fertilization outcomes in women with different infertility causes | Microbiol Spectr | 10.1128/spectrum.01255-24 | PRJNA1091060 | 120 | – | – | – | – | – | **120** |
| Zhou *et al.*, 2020 [83] | Correlation Between Fecal Metabolomics and Gut Microbiota in Obesity and Polycystic Ovary Syndrome | Front Endocrinol (Lausanne) | 10.3389/fendo.2020.00628 | PRJNA634229 | – | – | – | 33 | – | – | **33** |
| Zhu and Zhang, 2026 [84] | Correlation analysis between vaginal microbiota and quality of life across different female life stages | BMC Microbiol | 10.1186/s12866-026-04908-w | CRA035024 (PRJCA052690) | 132 | – | – | – | – | – | **132** |
| Zhu *et al.*, 2021 [85] | Prediction of Gut Microbial Community Structure and Function in Polycystic Ovary Syndrome With High Low-Density Lipoprotein Cholesterol | Front Cell Infect Microbiol | 10.3389/fcimb.2021.665406 | PRJNA734262 | – | – | – | 87 | – | – | **87** |
| **85 studies** | | | | | **8,282** | **2,129** | **1,083** | **1,540** | **177** | **32** | **13,243** |

–, no samples.
